# Dysregulation of a native eukaryotic plasmid reveals host factors required for surviving high ecDNA burden

**DOI:** 10.64898/2026.12.11.773402

**Authors:** Grant A. King, Nelia S. Perry, Dillon J. Conner, Janet M. Young, Fengyu Tu, Shannon Victor, Weini Huang, Benjamin Werner, Sue Biggins, Harmit S. Malik

**Author notes:** Correspondence should be addressed to; 1100 Fairview Avenue N A2-025, Seattle WA 98109, USA; Tel: (206) 667-4512. These authors contributed equally to this study (Nelia S. Perry, Dillon J. Conner). Present address: Molecular Medicine and Mechanisms of Disease (M3D) Graduate Program, Pattwell Lab, Seattle Children’s Research Institute, Seattle WA.

## Abstract

Extrachromosomal DNAs (ecDNAs) are present in all domains of life but evolutionarily transient in eukaryotes. The budding yeast two-micron (2µ) plasmid is a natural exception to this rule, persisting in its hosts for over 100 million years. We investigated the basis of its extraordinary stability. At native copy number, the 2µ plasmid imposes no fitness burden, which modeling showed is required for its long-term persistence. Mutation of host restriction factors leads to elevated 2µ copy number and a scaled fitness burden due to replication stress-associated cell cycle arrest. Using a transposon mutagenesis screen, we identified host genes critical for surviving 2µ over-proliferation, including the replication fork protection complex (FPC). FPC loss leads to runaway 2µ plasmid amplification, which drives compromised genomic integrity. Survival of a native eukaryotic ecDNA therefore relies on a fragile copy number equilibrium, a vulnerability that might be exploited to treat ecDNA-dependent cancers.

**Graphical abstract:** **Copy number shapes the fitness landscape of a native eukaryotic ecDNA.** (Left) At native copy number, the 2-micron (2μ) plasmid – a native eukaryotic ecDNA in budding yeast – imposes little-to-no fitness cost on its host, facilitating its long-term evolutionary persistence. (Middle) At high copy number, the plasmid triggers replication stress resulting in increased G2/M arrest. (Right) At extreme copy number, the plasmid results in even higher DNA damage, driving progressive cell cycle slowdown and catastrophic nuclear fragmentation.

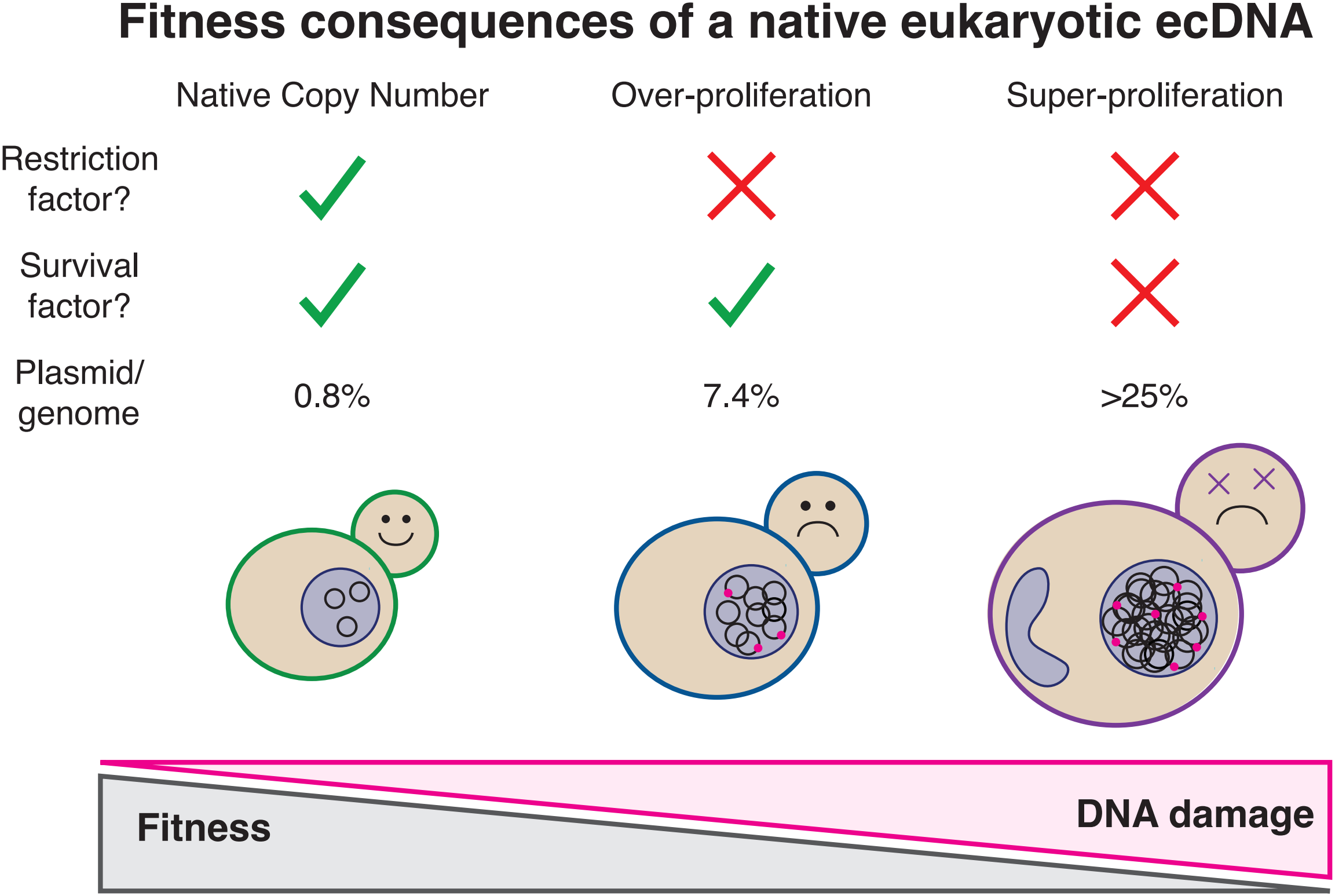

## Introduction

Extrachromosomal DNA (ecDNA), circular DNA that replicates outside of an organism’s chromosomes, is widespread throughout all domains of life^1^. Since uncoupled from the rules that regulate host genomes, ecDNA can rapidly change copy number to drive dramatic phenotypic outcomes^2^. In bacteria and archaea, plasmids persist over long evolutionary periods, spreading traits such as antibiotic resistance and virulence through populations. In eukaryotes, ecDNA is comparatively transient, typically arising in a subpopulation of cells before going extinct with its lineage. Despite being short-lived, eukaryotic ecDNA still has profound fitness effects: oncogene-containing ecDNA has been identified as a major driver of tumor evolution and cancer progression^3–5^. It remains unclear, then, why evolutionarily stable eukaryotic ecDNA is so rare.

The evolutionary success of an ecDNA is shaped by the cumulative fitness effect it has on a host cell, which balances the selective benefit of cargo genes against any metabolic or replicative burden it imposes^6^. For example, cancer-associated ecDNA enhances tumor cell fitness by facilitating high oncogene expression but imposes replication stress due to transcription-replication conflict^7–11^. These opposing forces drive ecDNA toward a copy number equilibrium set by its environment^12^. Disrupting this equilibrium is an appealing therapeutic strategy against ecDNA-driven cancers^8,9^.

Budding yeasts (*Saccharomycetaceae*) host one of only two known evolutionarily stable nuclear ecDNAs: the 2-micron (2μ) plasmid family (Figure 1A)^13,14^. The 2μ plasmid and its relatives have co-existed with their budding yeast hosts for over 100 million years (Figure 1B)^15,16^. Historically, the plasmid has been considered a parasite: it provides no known fitness benefit to its host and has been estimated to confer a 1-3% fitness cost per generation^17,18^. Despite this apparent cost, the plasmid has persisted at a high but stable copy number in the majority of *Saccharomyces cerevisiae* isolates sequenced to date^19,20^. Its natural copy number equilibrium provides an opportunity to study the forces that shape the evolutionary success of eukaryotic ecDNA.

**Figure 1.**
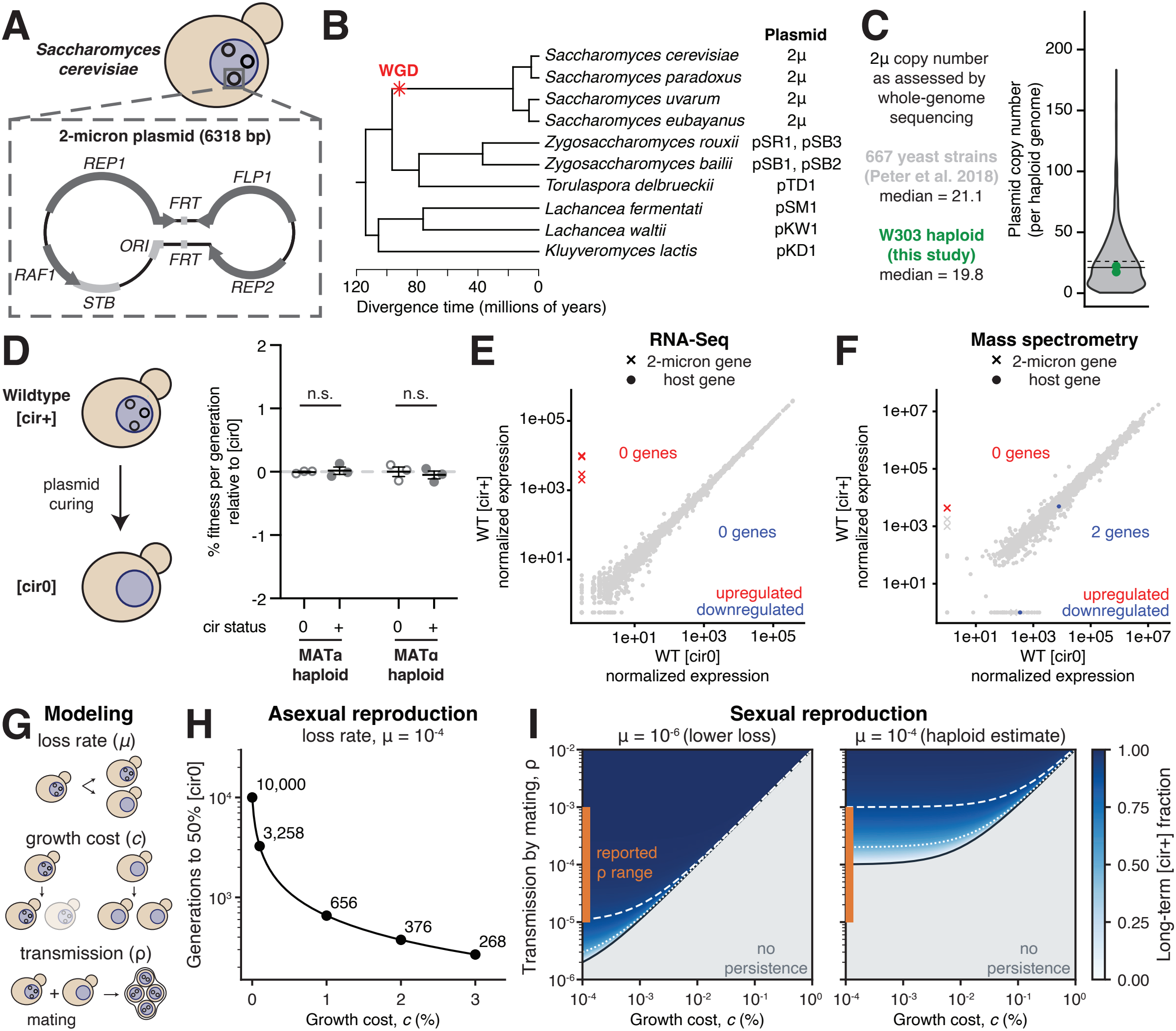
The 2-micron plasmid imposes no detectable fitness cost at native copy number. **(A)** Schematic of the 2-micron (2μ) plasmid^13^. **(B)** Phylogeny of *Saccharomycetaceae* species that contain 2μ-like plasmids^15,16^. **(C)** 2μ copy number measured by whole-genome sequencing in haploid wild-type (WT) W303 (green; this study) and in 667 [cir+] strains (out of 1011 sequenced)^19^. Solid line = median; dashed line = mean. **(D)** Competitive fitness measurements of two independently cured [cir0] lines and their [cir+] parents, normalized to mean [cir0] fitness matched for mating type. **(E)** mRNA levels in WT [cir0] and [cir+] cells measured by RNA-seq, averaged across triplicates. Of 6083 host transcripts quantified, none differed significantly (p_adj_ < 0.1, |fold-change| > 1.5). **(F)** Protein levels in the same strains as (E) measured using DIA mass spectrometry, averaged across triplicates. Two of 4999 host proteins quantified differed significantly (p_adj_ < 0.1, |fold-change| > 1.5). **(G)** Parameters used for a population model to predict long-term 2μ stability: (1) loss rate (*μ*); (2) growth cost (*c*); and (3) transmission rate (*ρ*). **(H)** Generations required for the 2μ-carrying fraction to fall from 100% to 50% without mating, as a function of growth cost *c* at loss rate *μ* = 10⁻⁴. **(I)** Long-term 2μ-carrying fraction as a function of growth cost *c* and transmission rate *ρ* at loss rate *μ* = 10⁻⁶ or 10⁻⁴. Solid black lines = persistence threshold (*ρ* = *c* + (1 − *c*)*μ*); white dotted and dashed lines = 50% and 90% carrier fractions; grey region = eventual loss; orange bars = reported range of *ρ*^36,37^. See Methods for details.

The long-term persistence of the 2μ plasmid involves both plasmid- and host-encoded machinery. In *S. cerevisiae*, the plasmid encodes four gene products that coordinate plasmid replication and segregation with the host genome^13,21^. The plasmid also co-opts host dependency factors for persistence, including DNA replication machinery for amplification and the mitotic spindle for inheritance via chromosomal hitchhiking^22–26^. At the same time, host cells restrict plasmid amplification: host SUMOylation of the plasmid-encoded recombinase Flp1 reduces its levels to prevent plasmid over-amplification and cell sickness^27–32^. In rare instances of spontaneous loss, the 2μ can re-enter populations by mating and non-Mendelian meiotic inheritance^33^. Certain strains, however, appear to have evolved to restrict 2μ plasmid propagation altogether^34^. The burden imposed by native and excess plasmid load that necessitates restriction remains incompletely understood.

In this study, we map the fitness landscape of the 2μ plasmid across a more than thirty-fold range in plasmid load. At native copy number, the 2μ plasmid imposes no detectable burden on its host, contrary to previous estimates. Evolutionary modeling demonstrates that this near neutrality is critical for the plasmid’s long-term persistence. In contrast, upon host restriction factor mutation, elevated plasmid copy number scales with fitness burden, driven by DNA damage-associated cell cycle arrest. Using a transposon mutagenesis screen, we identified host factors required to survive elevated plasmid load. These survival factors include the replication fork protection complex (FPC), which safeguards cellular survival by preventing runaway plasmid proliferation. In its absence, plasmid super-proliferation results in progressive cell cycle slowdown and compromised genomic integrity. Our work highlights the critical role of copy number equilibrium in the evolutionary success of an unusually stable eukaryotic ecDNA and reveals potentially conserved cellular vulnerabilities in eukaryotic cells with a high ecDNA burden.

## Results

### The 2-micron plasmid imposes no detectable fitness cost at native copy number

Like most natural isolates^19^, laboratory strains of *S. cerevisiae* typically carry the 2-micron (2μ) plasmid. To characterize the fitness effect of the 2μ plasmid at its native copy number, we generated plasmid-free isogenic strains. We selected W303 as a representative strain for our analyses, since whole-genome sequencing revealed that its haploid 2μ copy number (median = 19.8 copies) matches that of all 2μ-containing strains (median = 21.1 copies per haploid genome; Figure 1C)^19^. Using a step-arrest mutant of the Flp1 recombinase^35^, we independently cured one MATa and one MATα parent of the plasmid (Figure S1A). We then competed 2μ-containing ([cir+]) or 2μ-cured ([cir0]) strains against a *P_ACT1_-GFP* reporter strain to derive fitness per generation (Figure S1B). Previous estimates placed 2μ fitness burden at ∼1-3% per generation^17,18^. Surprisingly, we found that the 2μ had no detectable fitness cost in either cured line (Figure 1D). This was true for both haploids and diploids and for growth in different media (SC or YPD; Figure S1C-D). Despite comprising ∼0.8% of host genomic material, the 2μ plasmid therefore behaves as a commensal rather than a parasite at native copy number

To investigate whether the 2μ plasmid impacts its host at a molecular level, we measured whole-cell RNA and protein levels in isogenic [cir0] and [cir+] strains. The two gene expression metrics agreed well (Figure S1E); both showed remarkably little impact of the 2μ plasmid on host gene expression (Figure 1E-F). No host gene differed significantly at the RNA level (of 6083 detected), and only two (*OST6* and *RIM9*) differed at the protein level (of 4999 detected). These findings are consistent with the 2μ plasmid being under selection for minimal host burden.

To ask whether low plasmid burden is required for long-term persistence, we built a population model with three parameters (Figure 1G): (1) plasmid loss rate (*μ*)^17^, the rate at which a [cir+] cell divides to generate a [cir0] and [cir+] cell instead of two [cir+] cells; (2) growth cost (*c*)^17^, the fitness cost imposed on [cir+] cells by the 2μ plasmid; and (3) mating (*ρ*)^36,37^, the rate of plasmid re-introduction when a [cir+] cell mates with a [cir0] cell. Without mating, the 2μ plasmid is inevitably lost from populations even at zero fitness cost (Figure 1H). With mating, it persists only if cost is ∼0.1% per generation or lower (depending on *ρ*; Figure 1I). This remains true even if the plasmid is lost more rarely than host chromosomes (10^-6^)^38,39^, emphasizing how critical low fitness cost is to persistence. The 2μ plasmid therefore survives only by combining high-fidelity inheritance with a near-zero fitness burden. Such a combination may be difficult to achieve, which may help explain the rarity of stably inherited eukaryotic ecDNA.

### Host fitness burden scales with elevated plasmid copy number

Higher ecDNA copy number increases fitness burden across organisms, including in ecDNA-driven human cancers^6,12^. We therefore investigated how copy number shapes the fitness cost of the 2μ plasmid. To manipulate plasmid copy number, we used mutants in host restriction factors that regulate Flp1 levels^27–29,31^ (Figure 2A): the SUMO ligases Siz1 and Siz2, the SUMO-targeted ubiquitin ligases Slx5 and Slx8, the SUMO protease Ulp1, and the nuclear basket nucleoporins Mlp1 and Mlp2. Flp1 is targeted by SUMOylation for proteasomal degradation in wild-type cells; when this fails, excess Flp1 drives plasmid over-amplification and cell sickness.

**Figure 2.**
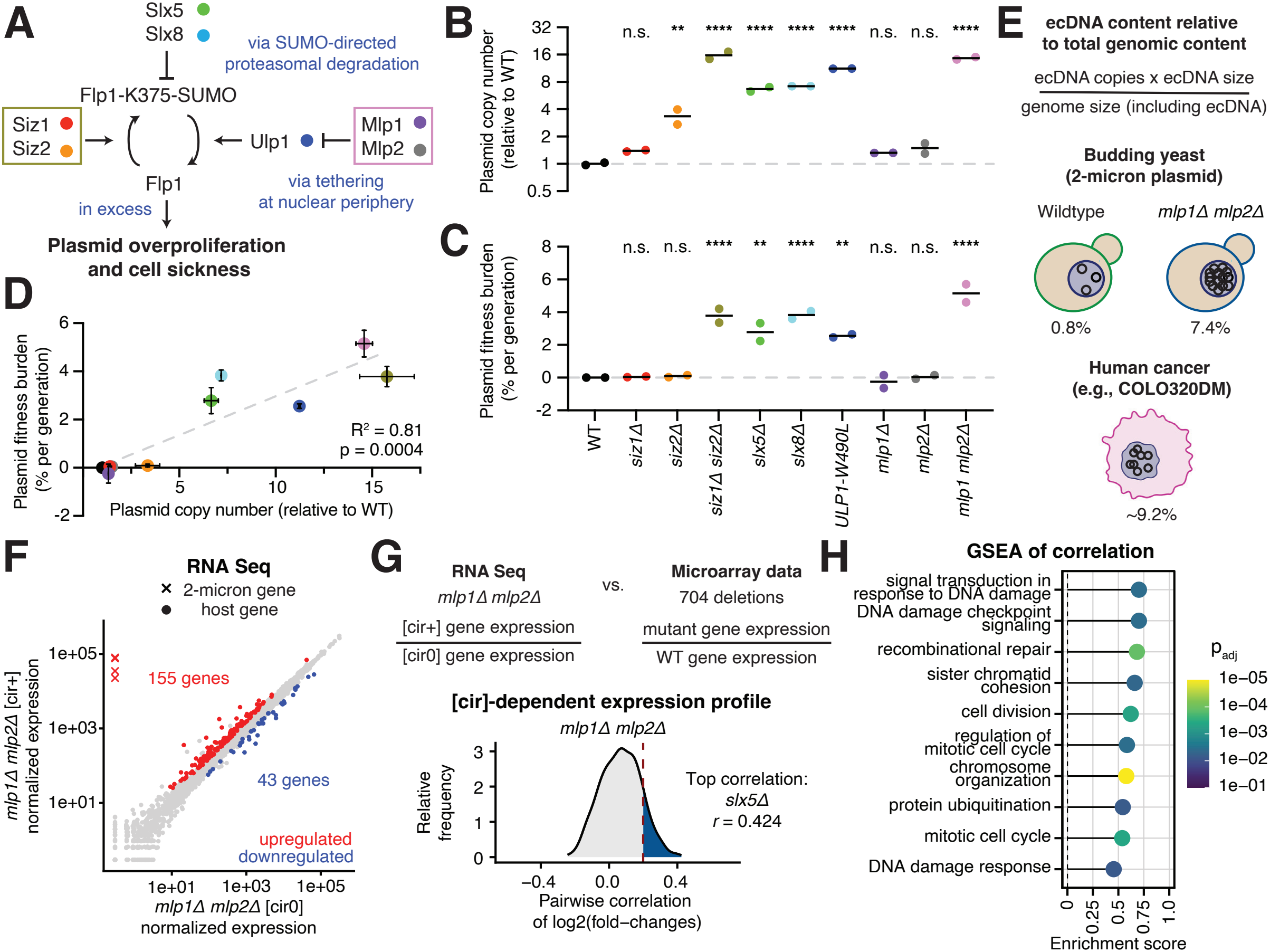
Host fitness burden scales with elevated plasmid copy number. **(A)** Schematic of how restriction factors control Flp1 levels via SUMOylation^27–29,31^. Mis-regulation of this pathway results in plasmid over-proliferation and cell sickness. **(B)** Plasmid copy number in restriction factor mutants measured by qPCR, normalized to mean WT [cir+] copy number. Cells were collected at saturation in SC. **(C)** Plasmid fitness burden in each mutant, defined as the fitness of the [cir0] strain minus that of the [cir+] strain. **(D)** Plasmid copy number versus fitness burden from (B) and (C). Copy number is plotted on a linear scale instead of a log_2_ scale as in (B). Dashed line = simple linear regression. **(E)** Relative genomic contribution of ecDNA in WT or *mlp1Δ mlp2Δ* yeast and in the ecDNA-containing cancer line COLO320DM. Yeast values are from whole-genome sequencing; cancer values are based on reported ecDNA size and copy number relative to a diploid genome^10^. **(F)** mRNA levels in *mlp1Δ mlp2Δ* [cir0] and [cir+] cells measured by RNA-seq, averaged across triplicates. Significantly changed genes (p_adj_ < 0.1, |fold-change| > 1.5) are colored, with the number of differentially regulated host genes indicated. **(G)** Distribution of correlations between plasmid-dependent expression differences in *mlp1Δ mlp2Δ* cells and microarray profiles of 703 deletion strains^40^ with *r* > 0.2 colored. **(H)** Gene set enrichment analysis (GSEA) performed on correlation scores from (G). The top 10 gene ontology (GO) biological process categories are shown.

We first assessed plasmid copy number by qPCR (Figure S2A) and found that some restriction factor mutants have a plasmid copy number more than tenfold higher than in wild-type cells (Figure 2B). This elevated plasmid load was verified by whole-genome sequencing (*mlp1Δ mlp2Δ*: median = 197.7 copies; Figure S2B) and is higher than that of any previously sequenced *S. cerevisiae* strain (maximum = 183.3 copies per haploid genome; Figure S2C)^19^, placing these mutants outside the natural range of plasmid load. We then measured competitive fitness of [cir0] and [cir+] restriction factor mutants (Figure S2D) to calculate plasmid fitness burden per generation (plasmid burden = [cir0] fitness -[cir+] fitness; Figure 2C). In contrast to our findings at native copy number, over-proliferation imposed strong fitness defects of up to ∼5% per generation. Moreover, burden increased with copy number across the mutant panel (R² = 0.81; Figure 2D), although modest amplification was tolerated without measurable cost (e.g., *siz2Δ*). Our finding that burden scales with plasmid copy number is consistent with previous work using *FLP1* overexpression to drive over-amplification^18^, indicating that this relationship is not specific to the mutants tested here.

We chose *mlp1Δ mlp2Δ* as the representative mutant for the remainder of our study because it had a relatively low fitness cost on its own (2.6% per generation) but the highest plasmid fitness burden (5.2% per generation; Figure 2B-C). Its plasmid content (7.4% of total genomic material) approaches the ecDNA content of some ecDNA-driven cancers, including COLO320DM cells (∼9.2%)^10^, placing the two systems under comparable ecDNA-imposed genomic load (Figure 2E). To gain molecular insight into this burden, we profiled gene expression in *mlp1Δ mlp2Δ* cells with or without the plasmid. At the RNA level, we found that 155 genes were upregulated and 43 were downregulated in a plasmid-dependent manner (Figure 2F, S2E). At the protein level, a comparable number of host genes were differentially regulated (114 upregulated and 114 downregulated; Figure S2F). Although there was only partial overlap between methods (Figure S2G), both detected plasmid-dependent changes that were absent at native copy number.

To identify the cellular processes affected by plasmid over-proliferation, we compared our data to a microarray dataset with expression profiles from 703 deletion strains^40^. We first validated this cross-platform comparison by confirming that RNA-seq data from an *rsc2Δ* strain correlated best with the microarray profile of *rsc2Δ* itself (Figure S2H). We then extended this approach to plasmid-dependent expression changes in *mlp1Δ mlp2Δ* cells. This comparison yielded 90 deletions with *r* > 0.2, the strongest belonging to another 2μ restriction factor *slx5Δ* (*r* = 0.42; Figure 2G). Importantly, the same approach applied to plasmid-dependent changes in wild-type cells identified no deletions with *r* > 0.2 (Figure S2I). The plasmid-dependent *mlp1Δ mlp2Δ* signature correlated with deletions of genes that have roles in the DNA damage response and/or cell cycle progression (Figure 2H), providing a hint at the primary defect in these cells.

### Elevated plasmid copy number triggers DNA damage-associated G2/M arrest

High 2μ levels have previously been linked to G2/M arrest and the formation of large-budded cells.^30,31^ We therefore asked how elevated plasmid copy number affects cell cycle progression. We performed ploidy staining in wild-type or restriction factor mutant (*mlp1Δ mlp2Δ*) cells with or without the 2μ plasmid upon release from α-factor synchronization. Total DNA content provided an orthogonal readout of plasmid amplification: it agreed with our qPCR estimate of *mlp1Δ mlp2Δ* [cir+] plasmid load and revealed substantial variation in plasmid copy number from cell to cell (Figure 3A). This elevated DNA content in *mlp1Δ mlp2Δ* [cir+] cells was accompanied by more cells remaining in G2/M (∼17% after synchronization; Figure 3B). Higher plasmid load correlated with arrest (Figure 3C), as cycling cells (the G1 peak) had lower DNA content than the whole population (the G2/M peak). Maintaining this steady-state G2/M fraction requires that at least ∼8% of newly born [cir+] cells arrest each division (see Methods), a lower bound that assumes arrest is irreversible. Apart from this elevated arrest rate, cell cycle progression was largely unaffected by the 2μ at native or elevated copy number (Figure S3A-C).

**Figure 3.**
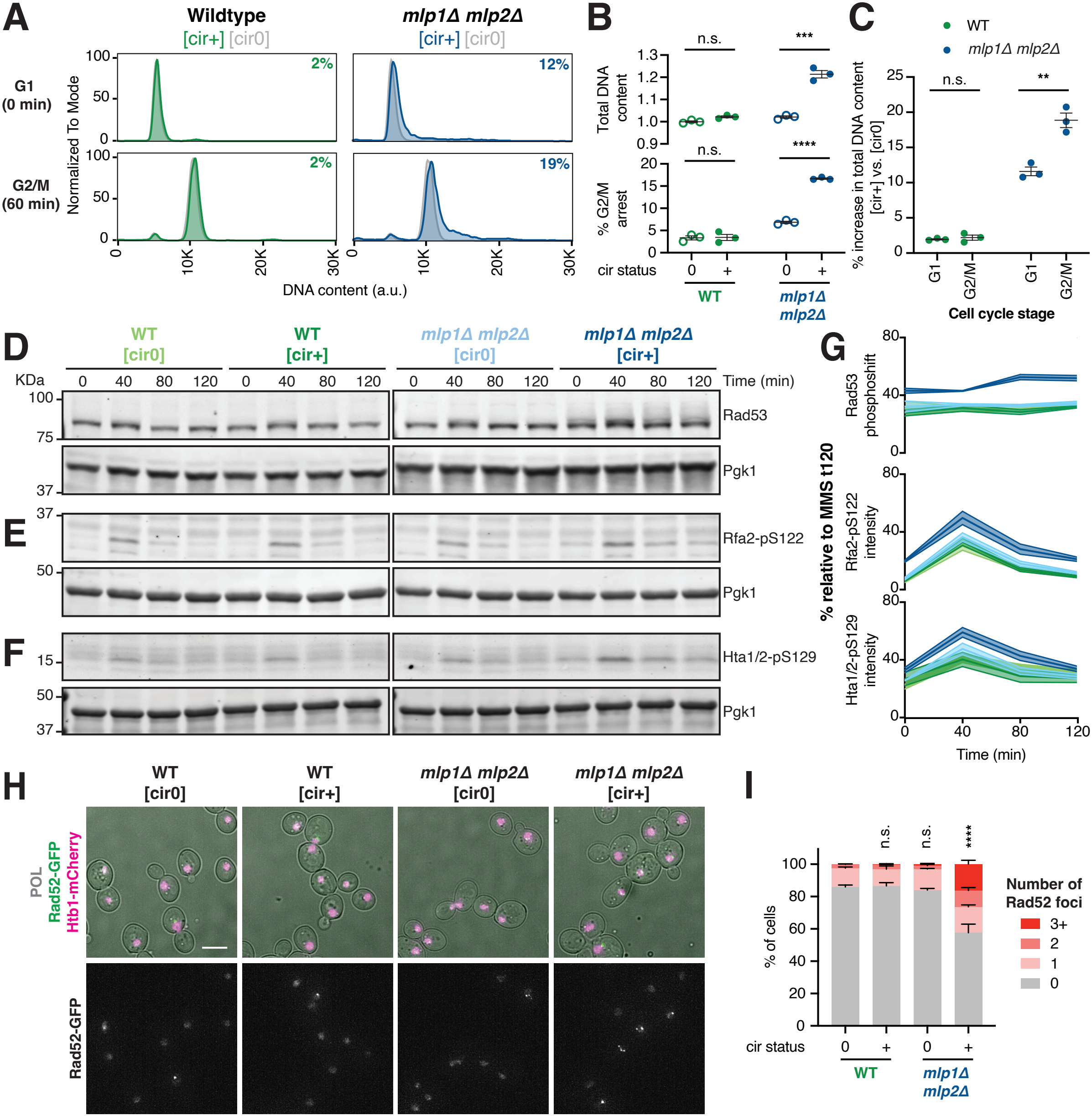
Increased plasmid copy number drives DNA damage-associated G2/M arrest. **(A)** Total DNA content of individual [cir0] or [cir+] cells in a WT or restriction factor mutant (*mlp1Δ mlp2Δ*) background, in G1 (0 minutes after α-factor release) or G2/M (60 minutes). Percentages are the average increase in DNA content of [cir+] cells compared to [cir0] cells. **(B)** Total DNA content (normalized to WT [cir0]) and percent of cells in G2/M after α-factor synchronization, for the genotypes in (A). **(C)** Increase in total DNA content of [cir+] cells relative to [cir0] cells in G1 or G2/M. **(D-F)** Representative Western blots of three DNA damage markers throughout the cell cycle (time relative to α-factor release), for the genotypes in (A): (D) Rad53, (E) Rfa2-pS122, (F) γH2A (Hta1/2-pS129). Pgk1 was used as a loading control. **(G)** Quantification of blots in (D-F) performed in triplicate. See Methods for details. **(H)** Representative images of cells with the genotypes in (A) containing DNA damage marker Rad52-GFP and histone Htb1-mCherry. Scale bar, 5μm. **(I)** Quantification of the number of Rad52 foci observed in cells of each genotype. Statistics compare the percent of cells with severe DNA damage (3+ foci).

Our transcriptomic correlations (Figure 2G) suggested that plasmid-dependent DNA damage contributes to G2/M arrest at high plasmid load. Over-proliferation requires homologous recombination^27,32^, raising the possibility that unrepaired damage from amplification-associated recombination intermediates contributes to arrest. We therefore tracked three DNA damage markers by Western Blotting as cells progressed through mitosis (Figure 3D-G; marker validation with genotoxic agents: Figure S3D-G): (1) Rad53 phosphorylation, a marker of DNA damage response activation^41^; (2) RPA phosphorylation (Rfa2-pS122), a marker of single-stranded DNA^42,43^; and (3) H2A phosphorylation (Hta1/2-pS129 or γH2A; equivalent to mammalian γH2Ax), a marker of chromatin at DNA damage sites^44^. At native copy number, the 2μ plasmid had no effect on any DNA damage marker. In contrast, 2μ over-amplification increased all three DNA damage markers throughout the cell cycle. While damage peaked after S-phase in wild-type cells (40 minutes), it was already elevated at α-factor release (0 minutes) in plasmid over-proliferating cells, indicating persistent DNA damage in cycling or arrested cells.

To examine DNA damage at single-cell resolution, we monitored Rad52-GFP foci as a readout of recombination-associated DNA damage (Figure 3H-I)^45^. Consistent with our Western blotting results, the plasmid had no effect at native copy number but increased Rad52 foci at elevated copy number. In particular, severe DNA damage (3+ Rad52 foci) was more frequently observed upon plasmid over-proliferation (Figure 3I, Figure S3H). Elevated plasmid-dependent DNA damage occurred at all cell cycle stages but increased upon cell cycle entry and remained high in G2/M (large-budded) cells (Figure S3I-J). Our data therefore indicate that over-proliferating cells incur DNA damage during replication that remains unrepaired in a subset of cells and is associated with G2/M arrest. ecDNA-containing cancer cells similarly experience elevated replication stress^9^, suggesting a shared burden of these very different eukaryotic ecDNAs.

### A transposon-mutagenesis screen identifies plasmid over-proliferation survival factors

Plasmid over-proliferation imposes a clear fitness burden (Figure 2), yet populations can at least transiently achieve a high copy number equilibrium where plasmid amplification is balanced by cell-cycle arrest (Figure 3). We hypothesized host factors must exist that allow cells to survive at this equilibrium. Unlike restriction factors, these “survival factors” should have little plasmid-dependent effect at native copy number but become critical once plasmid load is elevated. Because replication stress is a common burden of ecDNA in yeast and human cells, the vulnerabilities identified here may also be relevant in ecDNA-driven human cancers.

To identify 2μ over-proliferation survival factors, we performed a transposon-mutagenesis screen using a modified <u>Sa</u>turated <u>T</u>ransposon <u>A</u>nalysis in <u>Y</u>east (SATAY) approach (Figure 4A; see Methods and Figure S4 for optimization)^46–48^. We generated transposant libraries in four genetic backgrounds – wild-type and *mlp1Δ mlp2Δ* cells, with or without the plasmid – and monitored selection at four time points of outgrowth. Survival factors should show a specific signature: progressive loss of gene-disrupting insertions only in *mlp1Δ mlp2Δ* [cir+] cells (Figure 4B).

**Figure 4.**
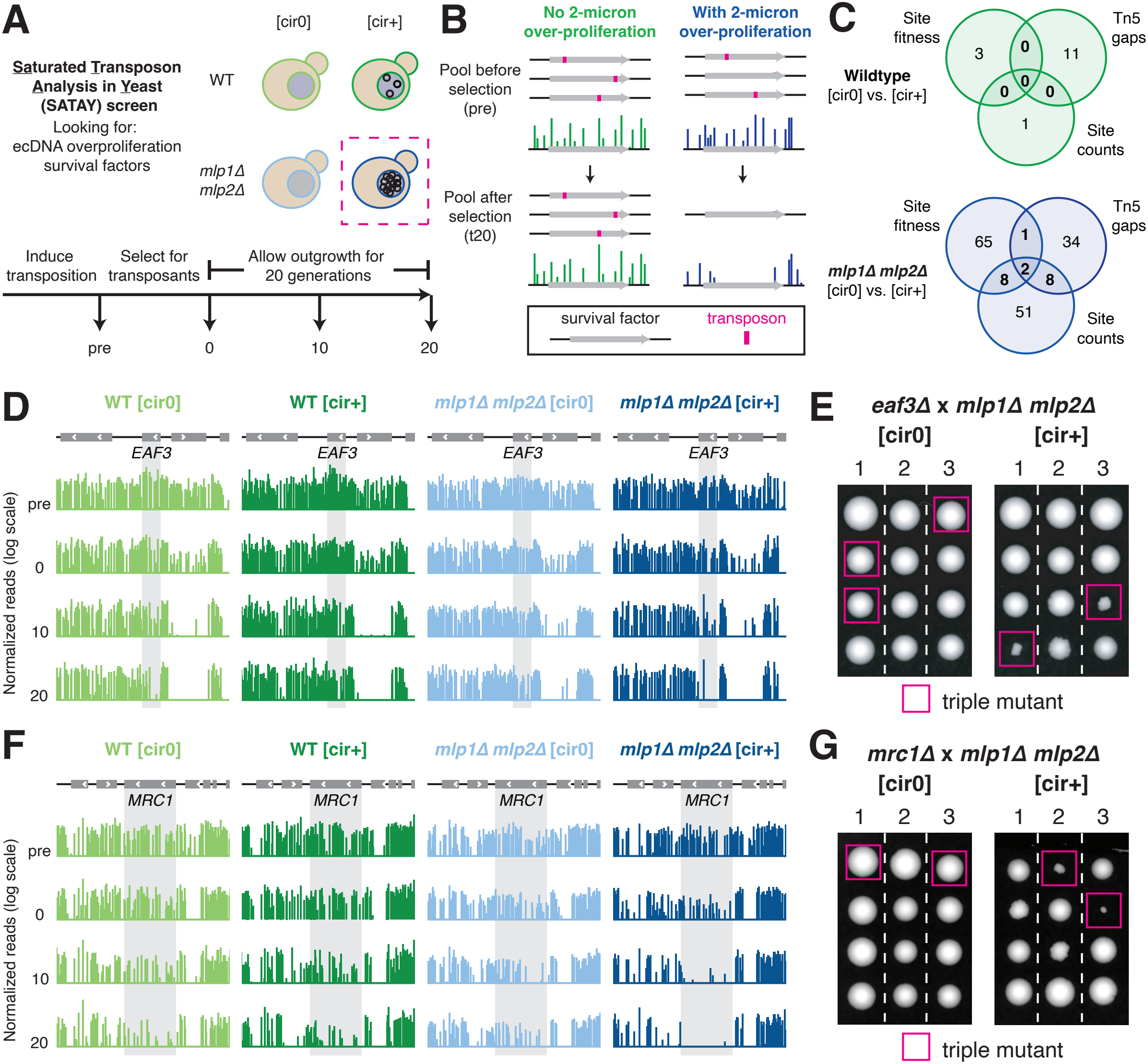
A transposon-mutagenesis screen identifies host factors required for survival of plasmid over-proliferation. **(A)** Design of the <u>Sa</u>turated <u>T</u>ransposon <u>A</u>nalysis in <u>Y</u>east (SATAY) screen^46–48^. At least three independent transposon mutagenesis libraries were generated in each of four genetic backgrounds: WT [cir0], WT [cir+], *mlp1Δ mlp2Δ* [cir0], and *mlp1Δ mlp2Δ* [cir+]. Libraries were sampled before selecting for transposants (“pre”), after selection (“t0”), and after ten or twenty generations of outgrowth (“t10” and “t20”). **(B)** Expected selection dynamics for transposon mutants in a survival factor. Insertions are present in all libraries before selection but depleted during outgrowth specifically in *mlp1Δ mlp2Δ* [cir+] libraries. **(C)** Genes with plasmid-dependent fitness effects called by the three different analysis methods in Figure S4I. Genes detected by more than one method (bolded) are higher confidence. Top, WT [cir0] versus [cir+]; bottom, *mlp1Δ mlp2Δ* [cir0] versus [cir+]. See Methods for details. **(D)** Transposon insertions across the 20 kb region containing *EAF3* (shaded) at each time point, with replicates pooled by genotype. Each peak is an independent insertion; height is normalized read count on a log_10_ scale. **(E)** Representative tetrad dissections of *eaf3Δ* [cir0] and [cir+] strains crossed to a *mlp1Δ mlp2Δ* [cir0] strain. Magenta boxes mark triple mutants. **(F)** As in (D) for *MRC1.* **(G)** As in (E) for *mrc1Δ*.

Our pooled starting libraries contained over 620,000 transposants per genotype, roughly one insertion every ∼20 bp. For each genotype, we compared transposition profiles with and without the plasmid using three analyses (Figure S4I), treating any gene called by at least two methods as high confidence. The wild-type [cir+] versus [cir0] comparison yielded no genes with plasmid-dependent fitness effects, consistent with minimal host burden at native copy number (Figure 4C). In contrast, the *mlp1Δ mlp2Δ* [cir+] versus [cir0] comparison yielded nineteen candidates, each depleted of gene-disrupting insertions specifically in [cir+] cells (Figure 4C; Table S8). Most of these genes tolerated insertions in wild-type cells, indicating that their fitness contribution is specific to the context of plasmid over-proliferation (e.g., *EAF3*: Figure 4D; *MRC1*: Figure 4F).

We selected six of nineteen candidate host survival factors for further validation. Five of these have replication- and/or chromatin-related functions: the fork protection complex member *MRC1*, the Rpd3(S) histone deacetylase members *EAF3* and *RCO1*, the CAF-1 member *CAC2*, and the COMPASS member *BRE2*. The sixth candidate gene, *YOR342C*, was uncharacterized. For each, we deleted the query gene (*geneXΔ*) and tested for plasmid-dependent synthetic sickness with *mlp1Δ mlp2Δ* by tetrad dissection (Figures 4E, 4G, S5A-D). We also measured plasmid copy number and burden for each deletion in wild-type and *mlp1Δ mlp2Δ* backgrounds (Figure S5E-H).

None of the tested genes showed substantial plasmid-dependent fitness effects or altered plasmid copy number in an otherwise wild-type background (Figure S5F). Additionally, no gene had plasmid-independent synthetic interactions with *mlp1Δ mlp2Δ* (Figure S5G). In contrast, five of the six genes exhibited synthetic sickness with plasmid over-proliferation (Figure S5H). Three deletions (*mrc1Δ*, *eaf3Δ*, *rco1Δ*) showed strong plasmid-dependent sickness with *mlp1Δ mlp2Δ* by tetrad dissection (Figure 4E, 4G, S5A). The cost was severe enough that *geneXΔ mlp1Δ mlp2Δ* [cir+] strains lost the 2μ plasmid during propagation (Figure S5H). While this precluded competitive fitness measurements, it demonstrates that elevated burden can drive rapid plasmid loss. Two deletions (*cac2Δ* and *bre2Δ*) showed moderate plasmid-dependent sickness by both assays (Figure S5B-C, S5H). These *geneXΔ mlp1Δ mlp2Δ* [cir+] strains had a plasmid copy number at least 2-fold higher than in *mlp1Δ mlp2Δ* alone (Figure S5H), suggesting that their sickness may stem from a further increase in plasmid burden. The uncharacterized gene showed no plasmid-dependent synthetic sickness upon re-testing (Figure S5D). Our survival factor screen therefore identified chromatin- and replication-related functions critical to host survival under high plasmid load.

### The replication fork protection complex prevents runaway plasmid amplification

Among validated survival factors, Mrc1 was of particular interest because it acts directly at the replication fork as part of the fork protection complex (FPC). The FPC is a broadly conserved heterotrimer that safeguards DNA replication, comprised of Mrc1/CLASPIN, Tof1/TIMELESS, and Csm3/TIPIN (Figure 5A)^49^. We hypothesized that the FPC ameliorates replication stress in cells with elevated plasmid load. Consistent with this, deletions of both additional members of the FPC – *TOF1* and *CSM3* – exhibited plasmid-dependent synthetic sickness with the restriction factors *mlp1Δ mlp2Δ* (Figure 5B-C), even though neither gene was recovered as a high-confidence screen candidate. This FPC requirement was also not specific to the restriction factors chosen for the screen, as *mrc1Δ* also showed plasmid-dependent synthetic sickness with *siz1Δ siz2Δ* (Figure 5D). The FPC is therefore a general survival factor in the context of plasmid over-proliferation.

**Figure 5.**
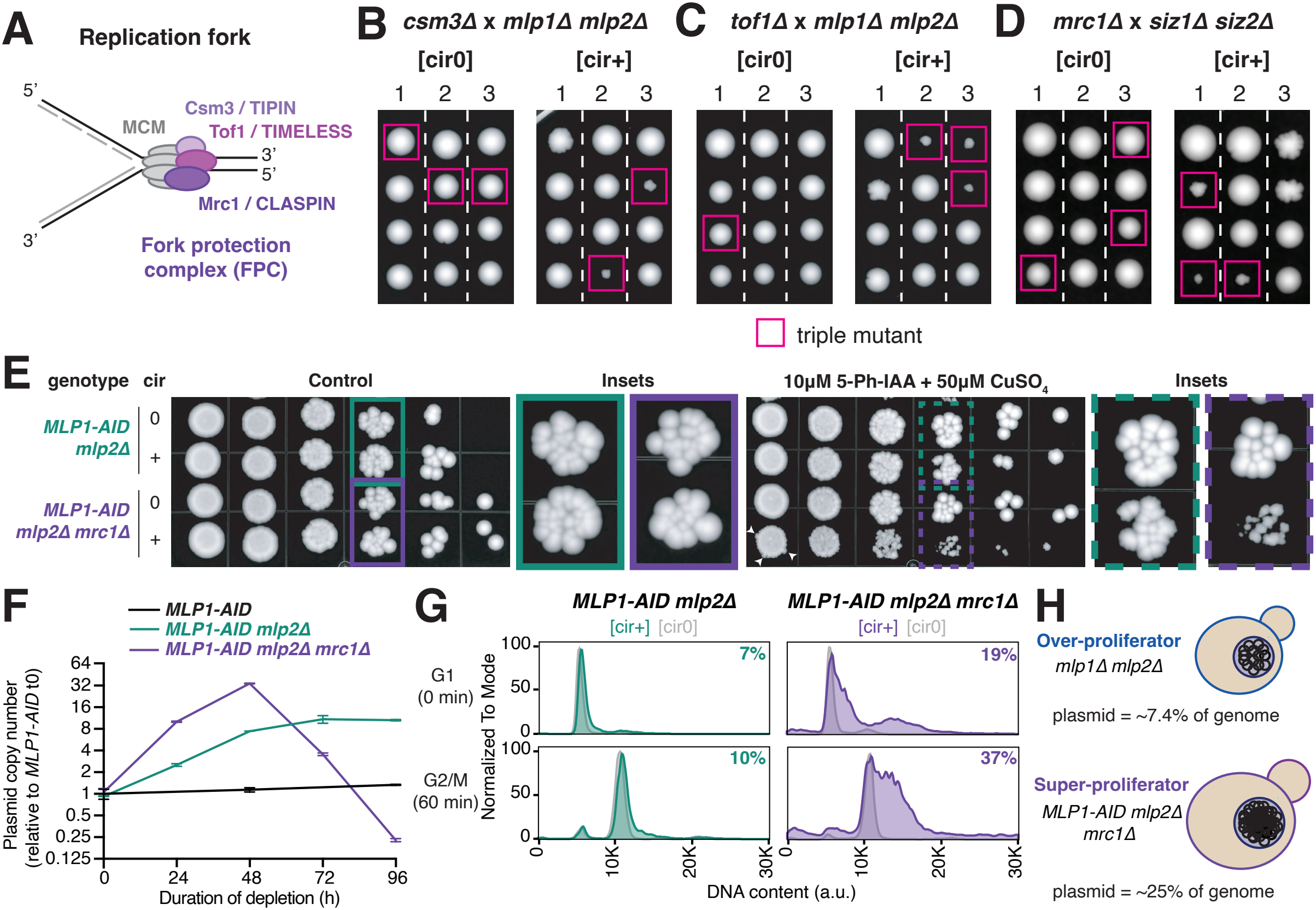
The replication fork protection complex prevents runaway plasmid amplification. **(A)** Schematic of the hetero-trimeric fork protection complex (FPC) interacting with the MCM helicase at a replication fork. The FPC consists of: Csm3 (TIPIN in humans), Tof1 (TIMELESS), and Mrc1 (CLASPIN). **(B)** Representative tetrad dissections of *csm3Δ* [cir0] and [cir+] strains crossed to a *mlp1Δ mlp2Δ* [cir0] strain. Magenta boxes mark triple mutants. **(C)** As in (B), for *tof1Δ* [cir0] and [cir+] strains crossed to a *mlp1Δ mlp2Δ* [cir0] strain. **(D)** As in (B), for *mrc1Δ* [cir0] and [cir+] strains crossed to a *siz1Δ siz2Δ* [cir0] strain. **(E)** Spot assays of [cir0] or [cir+] *MLP1-AID mlp2Δ* and *MLP1-AID mlp2Δ mrc1Δ* strains on control plates (YPD) or with auxin (YPD +10 μM 5-Ph-IAA + 50 μM CuSO₄). White arrowheads mark likely [cir0] escapees. One of two similar replicates is shown. **(F)** Plasmid copy number measured by qPCR in *MLP1-AID*, *MLP1-AID mlp2Δ*, and *MLP1-AID mlp2Δ mrc1Δ* strains upon extended *MLP1-AID* depletion. Depletion began at 0 hours and continued throughout the experiment, with 24 hours corresponding to ∼9-10 generations. **(G)** Total DNA content of [cir0] or [cir+] cells in an *MLP1-AID mlp2Δ* or *MLP1-AID mlp2Δ mrc1Δ* background at G1 (0 minutes after α-factor release) or G2/M (60 minutes). Percentages are the average increase in DNA content of [cir+] cells compared to [cir0] cells. See Methods for the depletion regimen. **(H)** Schematic comparing the plasmid content of “over-proliferators” (*mlp1Δ mlp2Δ*) and “super-proliferators” (*MLP1-AID mlp2Δ mrc1Δ*).

To characterize the role of the FPC in depth, we needed to study *mrc1Δ* populations before sickness-driven plasmid loss occurred (Figure S5H). We therefore developed a system to control when plasmid over-proliferation begins (Figure 5E). Tagging Mlp1 with an auxin-inducible degron (*MLP1-AID*)^50^ in an *mlp2Δ* background allowed for conditional induction of plasmid-dependent colony sectoring and cell sickness. Plasmid copy number in *MLP1-AID mlp2Δ* cells reached a high copy number equilibrium of ∼10-fold starting levels after ∼20-30 generations of depletion (Figure 5F), nearly matching *mlp1Δ mlp2Δ* (Figure 2B) and confirming that conditional depletion phenocopies the deletion.

Introduction of *mrc1Δ* into a *MLP1-AID mlp2Δ* background recapitulated the strong plasmid-dependent synthetic sickness we observed previously, with limited sectors of robust growth that likely represent plasmid-free escapees (Figure 5E). Unexpectedly, we also observed dramatically faster and higher plasmid amplification (Figure 5F). After ∼20 generations of depletion, plasmid copy number reached 34-fold starting levels or ∼25% of total DNA content. This did not represent a stable equilibrium: by ∼30 generations, plasmid-free cells began to take over the population (Figure 5F, S6A). Ploidy staining after extended depletion revealed a broad range of single-cell DNA levels, with some cells containing over twice as much DNA as [cir0] controls (Figure 5G). We conclude that the FPC protects host cells from runaway plasmid amplification, a phenomenon we term “super-proliferation” (Figure 5H).

### Plasmid super-proliferation results in a progressive breakdown of cellular physiology

Unlike over-proliferators (e.g., *mlp1Δ mlp2Δ*; Figure 3), super-proliferators (e.g., *MLP1-AID mlp2Δ mrc1Δ*) cannot maintain a high copy number equilibrium, collapsing after ∼30 generations (Figure 5). To understand what distinguishes them, we studied the acute effects of super-proliferation, depleting *MLP1-AID* for ∼40 hours to reproducibly generate super-proliferators before plasmid-free escapees emerge. At this timepoint, around 38% of super-proliferators remained in G2/M after α-factor synchronization (Figure 6A), requiring that at least ∼19% of newly divided cells arrest each cell cycle (see Methods). As in over-proliferators, arrested cells had higher DNA content than cycling cells, consistent with excess plasmid content driving the arrest (Figure S6B). Both arrested and cycling cells were larger than could be explained by DNA content alone (Figure 6B, S6C-D), suggesting that intermittent arrest uncouples cell growth from the cell cycle. Progression through the cell cycle was impaired at more than one stage: budding initiation and exit from G2/M were both slower than in [cir0] controls (Figure 6C, S6E-F). No such slowdown occurred in over-proliferators (Figure S3B-C). Runaway amplification therefore drives progressive dysregulation of cell physiology, which ultimately results in plasmid-free cells overtaking super-proliferators.

**Figure 6.**
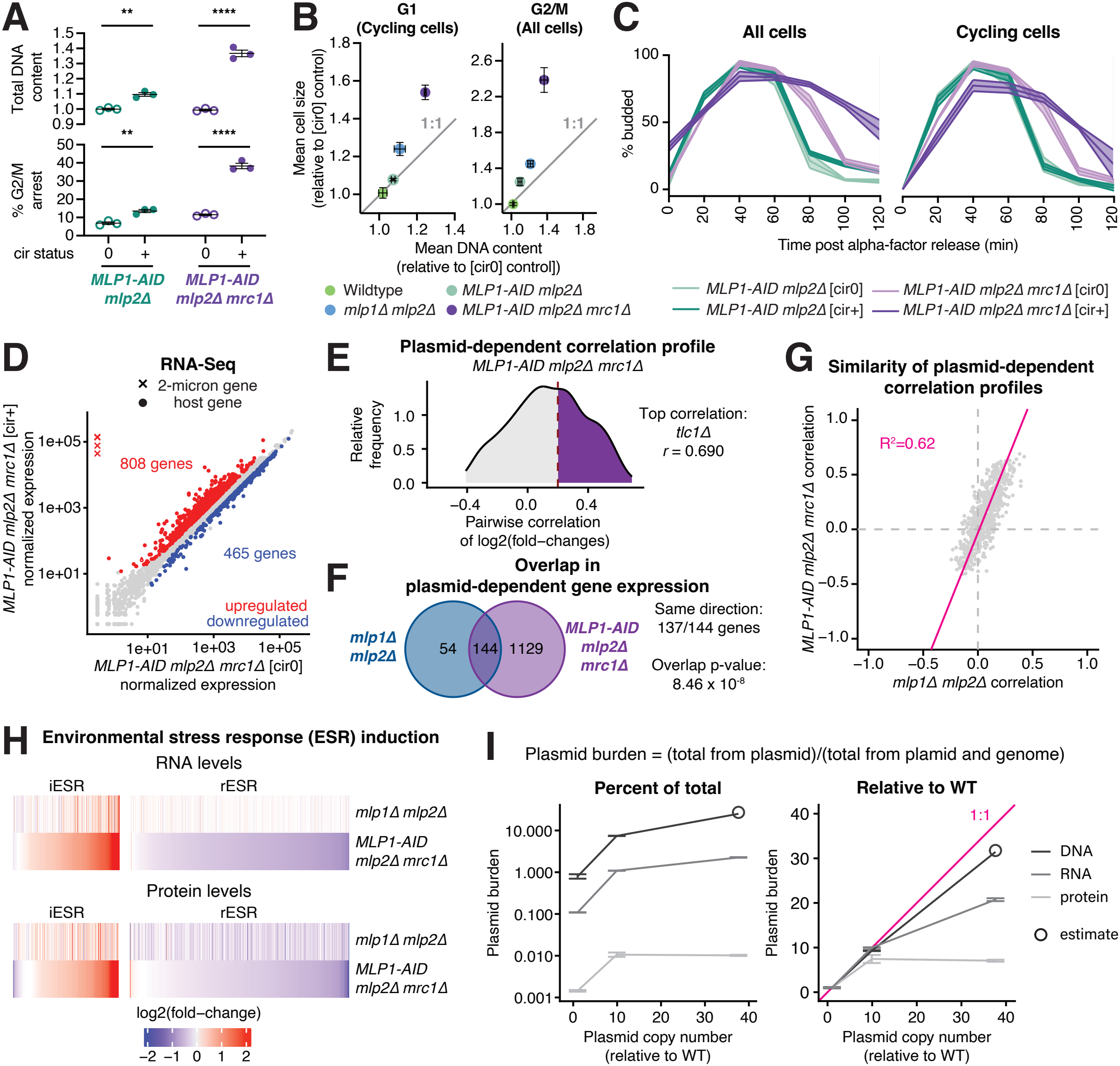
Plasmid super-proliferation triggers progressive breakdown of cellular physiology. **(A)** Total DNA content (normalized to WT [cir0]) and the percent of G2/M cells after α-factor synchronization, for [cir0] or [cir+] cells in an *MLP1-AID mlp2Δ* or *MLP1-AID mlp2Δ mrc1Δ* background. **(B)** Mean cell size (FSC-A) versus mean DNA content (Sytox) for [cir+] cells of the indicated genotypes, in cycling cells at G1 (0 minutes after α-factor release) and all cells at G2/M (60 minutes). WT and *mlp1Δ mlp2Δ* are normalized to WT [cir0]; *MLP1-AID mlp2Δ* or *MLP1-AID mlp2Δ mrc1Δ* are normalized to *MLP1-AID mlp2Δ* [cir0]. **(C)** Cell cycle progression assessed by budding index, for the genotypes in (A). (Left) Raw and (right) normalized values for cycling cells are shown. **(D)** mRNA levels in *MLP1-AID mlp2Δ mrc1Δ* [cir0] and [cir+] cells measured by RNA-seq, averaged across triplicates. Significantly changed genes (p_adj_ < 0.1, |fold-change| > 1.5) are colored, with the number of differentially regulated host genes indicated. **(E)** Distribution of correlations between plasmid-dependent mRNA expression differences in *MLP1-AID mlp2Δ mrc1Δ* cells and the microarray profiles of 703 deletions^40^ with *r* > 0.2 colored. **(F)** Overlap in genes with plasmid-dependent mRNA expression differences in *mlp1Δ mlp2Δ* and *MLP1-AID mlp2Δ mrc1Δ* cells. **(G)** Deletion-profile correlations for *mlp1Δ mlp2Δ* versus *MLP1-AID mlp2Δ mrc1Δ* cells. Dashed line = Deming regression. **(H)** Environmental stress response genes, either induced (iESR) or repressed (rESR), in *mlp1Δ mlp2Δ* or *MLP1-AID mlp2Δ mrc1Δ* cells at the mRNA and protein levels. **(I)** Total 2μ DNA (WGS or estimated), mRNA (RNA-seq), or protein (mass spec) burden versus 2μ copy number measured by qPCR (collected at log in YPD) for WT, *mlp1Δ mlp2Δ*, and *MLP1-AID mlp2Δ mrc1Δ* cells, either (left) as a percent of total cellular content or (right) scaled to WT. Total 2μ DNA burden or *MLP1-AID mlp2Δ mrc1Δ* was estimated based on qPCR values (see Methods).

To gain molecular insight into this breakdown, we profiled gene expression in super-proliferators. Plasmid-dependent changes affected over 20% of the genome (1273 of 6080 genes detected; Figure 6D, S7A). The plasmid-dependent transcriptional profile resembled that of many gene deletions (*r* > 0.2 for 297/703 knockouts, Figure 6E), although the strongest hits tended to be involved in DNA repair (Figure S7B). The top correlation was with *TLC1* (*r* = 0.690), the RNA component of telomerase, whose loss drives a DNA damage-based replicative senescence that may resemble the fate of super-proliferators^51^. The over- and super-proliferator expression signatures overlapped substantially: 144 of 198 over-proliferator genes were also plasmid-dependent in super-proliferators (p = 8.46 × 10⁻⁸; Figure 6F), with correlation profiles differing mainly in magnitude (Figure 6G). RNA and protein changes agreed more closely in super-proliferators than in over-proliferators (Figures S2J, S7C-D), consistent with increasing dysregulation as plasmid load rises.

The transcriptional resemblance of super-proliferators to so many different deletions suggested induction of general stress responses. Indeed, we found that the environmental stress response (ESR), a gene expression program triggered by various stressors^52^, was active in over-proliferators and even more strongly active in super-proliferators (Figure 6H). We also observed graded induction of the *DUN1* regulon, including the nucleotide synthesis genes that Dun1 derepresses (Figure S7E)^53–55^. Thus, both general stress signaling and specific DNA damage signaling scale with plasmid burden.

To determine whether the cellular dysregulation observed in super-proliferators reflects increased macromolecular burden of the plasmid, we assessed 2μ RNA and protein output across the copy number gradient (Figure 6I). RNA output increased with plasmid DNA but was ∼10-fold lower, contributing between 0.1% of the total mRNA pool in wild-type cells to 2.3% in super-proliferators. Translational burden was even lower: protein output did not increase between over- and super-proliferators, contributing between 0.001% of the protein pool in wild-type cells to 0.01% in super-proliferators without accounting for any differences in protein detectability by mass spectrometry. These trends hold for individual 2μ genes (Figure S7F-G), implying that cell sickness is not driven by the overexpression of any particular 2μ protein. We posit that replication stress, rather than macromolecular burden, is the primary cause of the breakdown in cell physiology at elevated plasmid load.

### Plasmid super-proliferation drives compromised genomic integrity

We hypothesized that, if replication stress drives super-proliferator cell sickness, it should increase across the plasmid copy number gradient. We therefore asked whether DNA damage scaled with cell cycle arrest in over- and super-proliferators. By Western blotting, all tested DNA damage markers correlated well with the percent of cells remaining in G2/M after α-factor synchronization (Figure 7A). By microscopy, severe DNA damage (3+ Rad52-GFP foci) also strongly correlated with arrest (Figure 7B, S8E-F). As expected based on the FPC’s role in replication, mutants of *MRC1* also showed plasmid-independent replication stress as they progressed through S-phase, but this was resolved more quickly in [cir0] cells than in [cir+] cells (Figure S8A-F). Notably, super-proliferator DNA damage peaked in small-budded cells at levels markedly higher than in isogenic [cir0] controls (Figure S8G-H), implicating S-phase as the main cell cycle stage when plasmid-driven damage arises. We conclude that replication stress is likely the proximal cause of plasmid-dependent fitness defects based on its graded induction across the copy number spectrum.

**Figure 7.**
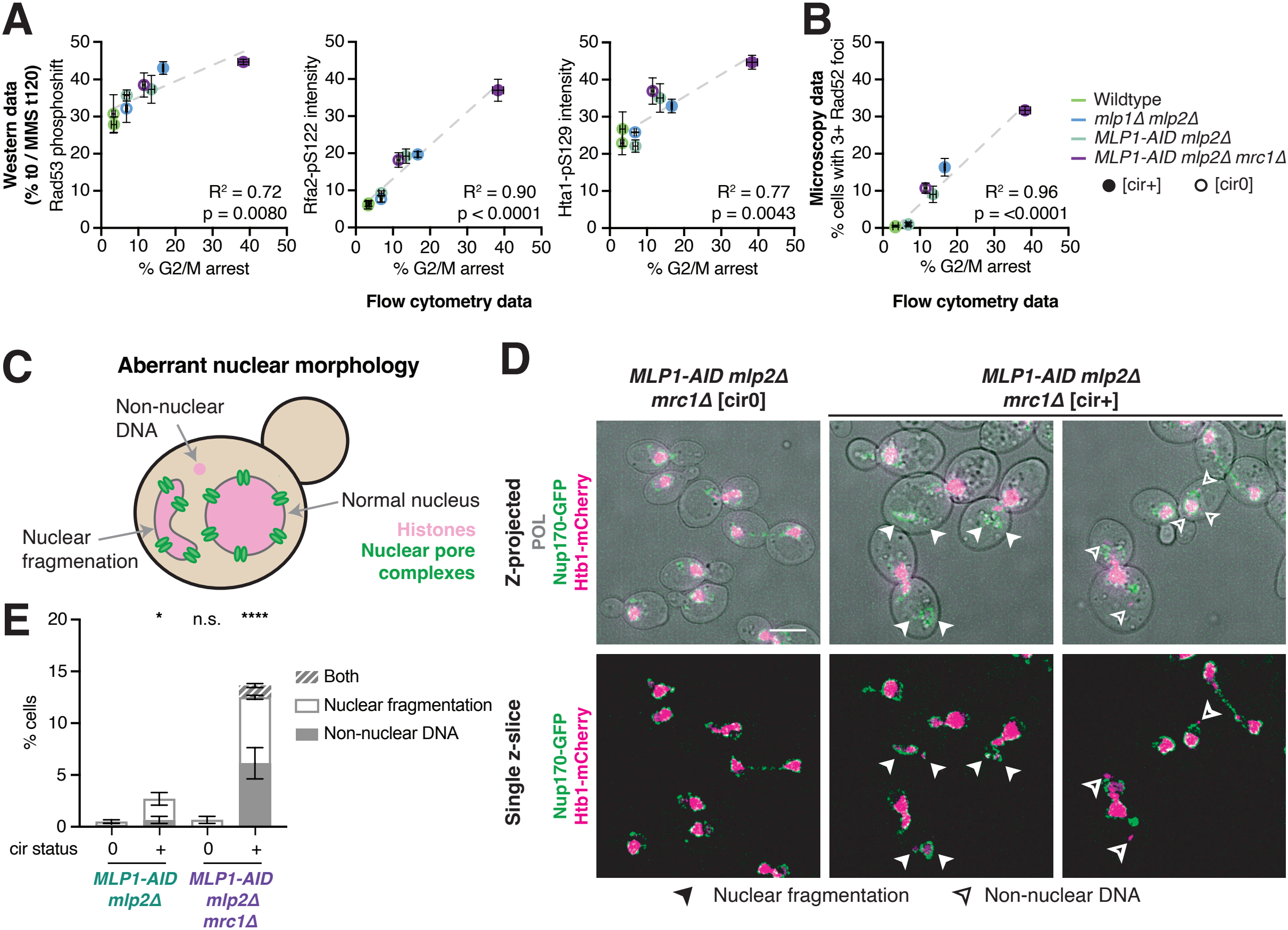
Plasmid super-proliferation compromises genomic integrity. **(A)** DNA damage markers measured by Western blotting versus percent of cells in G2/M measured by flow cytometry, both assessed at 0 minutes after α-factor release. Markers are normalized to levels in WT [cir0] cells after 120 minutes of 0.033% MMS treatment. (Left) Rad53 phosphoshift, (middle) Rfa2-pS122 intensity, and (right) γH2A (Hta1/2-pS129) intensity. **(B)** Frequency of severe DNA damage (3+ Rad52 foci) measured by microscopy in log-phase cultures versus percent of cells in G2/M measured by flow cytometry at 0 minutes after α-factor release. For (A-B), dashed lines = simple linear regression. **(C)** Aberrant nuclear organization scored by microscopy: “nuclear fragmentation,” histone signal outside the primary nucleus surrounded by nuclear pore complexes; “non-nuclear DNA,” histone signal outside the primary nucleus not surrounded by nuclear pore complexes. **(D)** Representative images of *MLP1-AID mlp2Δ mrc1Δ* [cir0] or [cir+] cells with nucleoporin Nup170-GFP and histone Htb1-mCherry. Scale bar, 5μm. **(E)** Quantification of aberrant nuclear organization in *MLP1-AID mlp2Δ* and *MLP1-AID mlp2Δ mrc1Δ* [cir0] or [cir+] cells. Statistics compare the frequency of cells with any aberrant nuclear morphology.

We asked whether sustained damage and arrest in super-proliferators are accompanied by defects in genomic organization. Extended G2/M arrest can produce aberrant mitoses, as observed in the context of telomere erosion and senescent cells with extrachromosomal rDNA circles^56,57^. Mitotic errors in cancer cells can also produce ecDNA-containing micronuclei or cytoplasmic ecDNA^58,59^. We therefore monitored nuclear morphology using the nucleoporin Nup170-GFP and histone Htb1-mCherry (Figure 7C). Remarkably, histone signal was often found in extra nuclear compartments or outside of the nucleus altogether in super-proliferator populations, with ∼15% of cells showing one or both types of nuclear aberration compared to <1% in isogenic [cir0] cells (Figure 7D-E). This fragmentation was only weakly enriched in over-proliferators (<3%; Figure 7E, S8I), indicating that it is an emergent feature of extreme plasmid load. Extraordinary plasmid load therefore drives aberrant nuclear morphologies that may ultimately cause cell death and population collapse.

## Discussion

Our study provides three snapshots of the burden imposed by a native eukaryotic ecDNA at copy numbers that span over an order of magnitude. At native copy number (0.8% genomic content), the 2μ plasmid has little to no impact on host physiology, facilitating its persistence over 100 million years (Figure 1). Upon restriction factor mutation, the 2μ exists a high-copy number equilibrium (7.4% genomic load), in which plasmid over-proliferation is balanced by DNA damage-associated cell cycle arrest (Figure 2 and Figure 3). Survival factors, including the replication fork protection complex (FPC), allow cells to sustain this elevated load (Figure 4). Without the FPC, runaway plasmid amplification pushes the plasmid past 25% of genomic content (Figure 5). This super-proliferation is unstable, driving a breakdown of cellular physiology and genomic integrity due to replication stress (Figures 6 and 7). The plasmid’s success therefore depends on a copy number equilibrium enforced by the host. When this balance is disrupted, the consequences are catastrophic for the plasmid and the host alike.

We posit that the 2μ plasmid largely acts as a commensal, rather than a parasite, to its budding yeast hosts (Figure 1). Although our methodology cannot exclude a subtle fitness cost (<<1%), we show that the cost is more than an order of magnitude lower than previously reported^17^, a conclusion independently supported by our reanalysis of published experimental evolution data (Supplemental Note 1). Low cost is an absolute requirement for the long-term evolutionary persistence of the 2μ plasmid, unless it confers an unknown context-dependent adaptive benefit. This does not make the plasmid less selfish – it retains a full complement of machinery dedicated to its own propagation – but its selfish ends require minimizing host burden. We posit that, when restriction fails, the resulting cost may ultimately drive plasmid loss from natural populations. In this way, loss-of-function mutations in plasmid restriction or survival factors would have the same consequence as gain-of-function mutations that inhibit plasmid propagation^34^.

Restriction factors that restrain 2μ copy number have been known for decades; our screen identified a distinct class of genes – “survival factors” – that allow cells to endure elevated copy number (Figure 4). How survival factors beyond the FPC safeguard host fitness remains to be determined. Notably, several of them, including members of the FPC and the Rpd3(S) deacetylase complex, were previously reported to have negative genetic interactions with SUMO pathway and nuclear pore mutants that are themselves restriction factors^60,61^. Because the yeast deletion collection was generated in a [cir+] background (BY^34^), these interactions were scored with the plasmid present and may reflect plasmid-dependent roles rather than canonical functions. Consistent with this, none of our survival factors show plasmid-independent interactions with *mlp1Δ mlp2Δ* (Figure S5). Systematically examining interactions with restriction factors, including synthetic rescue, could reveal mechanisms of plasmid maintenance or additional pathways disrupted by ecDNA over-proliferation.

We show that the 2μ plasmid drives DNA damage and cell cycle arrest as its copy number rises (Figures 3 and 7). Oncogene-containing ecDNA similarly accumulates replication stress at high copy number, suggesting that ecDNA-borne replication stress may be a conserved vulnerability of ecDNA-containing eukaryotic cells^7,9^. Damage on cancer ecDNA arises from transcription-replication conflict;^9^ however, the source of 2μ replication stress remains unknown. Relative plasmid transcriptional output stays low even in super-proliferators (Figure 6), but increased Flp1-driven replication could still create conflict by sending more forks through the same transcription units. Alternatively, elevated Flp1 might generate damage more directly, through recombination intermediates or adducts that collide with replication forks. Plasmid-borne DNA damage may itself contribute to amplification, since homologous recombination is required for over-proliferation^27,32^. If so, mutations that exacerbate replication stress like FPC loss might drive plasmid super-amplification through a feed-forward cycle: plasmid-borne replication stress generates recombinogenic damage, driving amplification and in turn more stress.

Plasmid super-proliferation ultimately compromises genomic integrity, producing aberrant nuclear morphology (Figure 7). It remains unknown whether specific genomic regions preferentially localize to the nuclear fragments and non-nuclear DNA that form. Mis-segregating plasmids may remain at the anaphase bridge and become separated from the primary nucleus during karyokinesis, as recently observed for synthetic ecDNA formed in *Schizosaccharomyces pombe* (Takahiro Asanuma and Je Boeke, personal communication). Alternatively, rDNA localizing to nuclear envelope flares might preferentially be separated from the primary nucleus, as observed in other contexts with extended G2/M arrest^56,57,62^. Cancer ecDNA is associated with similar fitness-reducing mitotic errors, including micronucleation and cytoplasmic ecDNA^58,59^. Increased plasmid load may also increase host genomic damage. The large increase in DNA, including the introduction of one new early-firing origin per copy of the 2μ plasmid^63^, could deplete critical factors involved in DNA replication or repair. Recent studies show that budding yeast tolerates large additions of non-coding DNA without elevated damage, but that DNA carried few native origins and replicated late^64,65^. The proximal cause of arrest and death in super-proliferators may be a combination of the plasmid- and genomic-based DNA damage.

The 2μ plasmid has persisted for over 100 million years by combining high-fidelity inheritance with a low fitness cost, but this balance is fragile: elevated copy number imposes a host fitness cost that can lead to population-wide plasmid loss. Our model suggests that, even with faithful inheritance, the fitness window allowing ecDNA persistence is narrow, potentially explaining why stable eukaryotic ecDNAs are so rare. At the same time, this fragility represents a therapeutic opening for ecDNA-dependent cancer. If ecDNA persists only while its burden stays low, then elevating that burden – by exacerbating replication stress or by disrupting survival factors like those identified here – should drive ecDNA loss from tumor populations. Manipulating the host factors that restrict the 2μ plasmid shows what happens when the balance fails, converting a commensal into a parasite.

### Limitations of this study

We acknowledge the following limitations. First, our competitive fitness assay cannot exclude a subtle cost for the 2μ plasmid at native copy number. Second, although we compared isogenic [cir0] and [cir+] strains to make conclusions about plasmid load, plasmid-independent functions of restriction and survival factors may exacerbate plasmid-dependent costs. Third, our transposon-mutagenesis screen did not generate an exhaustive list of genes with plasmid-dependent fitness effects: the selection duration likely precluded identification of novel restriction factors, since maximal over-proliferation requires many generations, and it missed *bona fide* survival factors such as the FPC members *CSM3* and *TOF1*, perhaps due to variability in library construction and strict statistical cut-offs.

## Acknowledgements

We thank all past and present members of the Biggins and Malik labs for their constructive comments and support. We thank Benoit Kornmann and Agnes Michel for generously sharing SATAY reagents and expertise. We thank Takahiro Asanuma and Jef Boeke for sharing their manuscript with us prior to publication. We additionally thank Richard Adeyemi, Gina Alvino, Anthony Bedalov, Bonita Brewer, Anderson Frank, Sam Hart, Michelle Hays, M.K. Raghuraman, Tina Sing, Toshi Tsukiyama, Linda Warfield, and the entire eDyNAmiC team for their helpful conversations and experimental advice. Assistance for proteomics experiments was provided by the Fred Hutchinson Cancer Center Proteomics & Metabolomics Resource, and assistance for SATAY genomics experiments was provided by the Fred Hutchinson Cancer Center Genomics & Bioinformatics Shared Resource (RRID:SCR_022606).

## Author contributions

Conceptualization: G.A.K. and H.S.M. Methodology: G.A.K., N.S.P., J.M.Y., F.T., W.H., B.W., S.B., and H.S.M. Investigation: G.A.K., N.S.P., D.J.C., F.T., and S.V. Formal analysis: G.A.K., N.S.P., J.M.Y., and F.T. Validation: G.A.K., N.S.P., D.J.C., J.M.Y., F.T., and S.V. Visualization: G.A.K., F.T., and H.S.M. Resources: G.A.K., N.S.P., and D.J.C., J.M.Y., F.T. Data curation: G.A.K., J.M.Y., F.T., and H.S.M. Funding acquisition: G.A.K., S.B., and H.S.M. Project administration: G.A.K., W.H., B.W., S.B., H.S.M. Supervision: G.A.K., W.H., B.W., S.B. and H.S.M. Writing—original draft: G.A.K. and H.S.M. Writing—review and editing: G.A.K., N.S.P., D.J.C., J.Y., F.T., S.V., W.H., B.W., S.B., and H.S.M.

## Methods

### Strain construction

Strains, primers, and plasmids used in this paper are included in Table S1. All strains are derivatives of *Saccharomyces cerevisiae* strain W303. Deletions and C-terminal tagging of endogenous alleles were generated using standard PCR-based methods unless otherwise noted.^66,67^ To generate Htb1-mCherry, we amplified an allele previously generated in SK1 using oGK127 and oGK128 and introduced it into W303^68^.

To cure strains of the 2μ plasmid, a step-arrest mutant of Flp1 (Flp1-H305L) was used^35^. In brief, a URA-marked plasmid containing GAL-inducible Flp1-H305L (pGK19) was introduced to each strain of interest. Strains were struck for singles 2x on -URA +GAL media, before being struck out 1x on YPD to allow loss of pGK19. Loss of pGK19 was confirmed by lack of growth on -URA plates; loss of the native 2μ plasmid was confirmed using two primer sets specific to the 2μ plasmid (Set #1: oGK78 and oGK79, Set #2: oGK177 and oGK178; Figure S1A).

To generate the *ULP1-W490L* allele (also known as *nib1*)^30,31^, CRISPR-Cas9 editing was used^69^. Golden Gate assembly was used to integrate a gRNA (5’-ATTAAACGCCACTGTATTAG-3’) binding within the *ULP1* ORF in a URA3-containing centromeric plasmid with *P_PGK1_-Cas9* (a gift from Elçin Ünal). This plasmid (pGK51) and a template amplified from a gene block containing the desired mutation (gbGK2) were co-transformed into yeast. The construct introduced the W490L mutation (5’-TGG-3’ → 5’-CTC-3’), as well as a synonymous mutation to disrupt the PAM (T465T, 5’-ACC-3’ → 5’-ACA-3’). Following transformation into yeast, the allele was confirmed by sequencing.

To generate a ubiquitously expressed GFP reporter, a construct containing GFP driven by the *ACT1* promoter (-1000 to -1 bp relative to *ACT1*) was cloned into a *HIS3* single integration vector (*his3::P_ACT1_-GFP-KanMX*; pGK60). The cassette was marked with KanMX instead of His3 to match auxotrophy with competitors.

### Competitive fitness assays

To measure competitive fitness, a query strain was mixed 50:50 by OD with a strain matched for ploidy and mating type that constitutively expressed GFP (*his3::P_ACT1_-GFP-KanMX*; haploid MATa: yGK371, haploid MATα: yGK372, diploid MATa/α: yGK375 and yGK795). The mix was back-diluted to an OD of 0.02 OD/mL and allowed to grow up for ∼24 hours to saturation, which we estimated to be approximately 10 generations. The mixes were then back-diluted once more, for a total of 48 hours of growth or 20 generations. All competition assays were carried out in a defined synthetic complete (SC) medium, unless otherwise noted^48^.

Cells were collected for formaldehyde fixation at three time points: after the initial mix (0 hours) and after outgrowth (24 hours and/or 48 hours). Between 0.5-2 total ODs of cells were incubated in 3.7% formaldehyde for 15 minutes at room temperature, washed with 0.1 M Potassium Phosphate pH 6.4, and stored in KPi Sorbitol (0.1 M potassium phosphate, 1.2 M sorbitol, pH 7.5) at 4 °C until flow sorting. We analyzed around 10000 events by flow cytometry at each time point. Downstream analysis was performed in FlowJo Flow Cytometry Analysis Software, with cell size-normalized GFP intensity (GFP-A/FSC-A) gated according to a GFP+ only control.

Fitness was derived from the percent of GFP-negative cells after outgrowth relative to the initial mix (Figure S1B). Fitness was calculated with the percent of GFP-negative cells at 48 hours of outgrowth (∼20 generations), unless the query strain was very sick (<5% abundance at 48 hours) in which case 24 hours of outgrowth (∼10 generations) was used instead. Two strains – one MATa and one MATα – were tested for each genotype. Fitness agreed well between both replicates for all genotypes (44 total tested), with the following exception. For *bre2Δ* [cir0] MATα, an unexplained sickness was present likely due to a background mutation, so the strain was excluded from downstream analysis.

### Plate-based growth assays

For tetrad dissection-based growth assays, crosses were performed between a [cir0] or [cir+] query gene deletion strain and a [cir0] restriction factor mutant strain (e.g., *mlp1Δ mlp2Δ* or *siz1Δ siz2Δ*) on a YPD plate (20 g/L Bacto peptone, 10 g/L Bacto yeast extract, 17 g/L Bacto agar, 20 g/L dextrose). Individual diploids were selected by micro-manipulation and allowed to grow for 2 days at 30 °C, before being transferred to potassium acetate (KAc) plates (10 g/L potassium acetate, 0.1 g/L adenine, 0.1 g/L uracil, 1 g/L yeast extract, 1.5 g/L dextrose, 17.5 g/L Bacto agar) and allowed to incubate for 2 days at 30 °C. At least 11 tetrads were dissected onto YPD plates and imaged after 3 days of growth at 30 °C. Unless otherwise noted, both [cir0] and [cir+] dissections were performed in parallel. Only dissections for which >50% tetrads had no un-explainable sickness or death were used; if necessary, a second diploid from the same cross was dissected instead.

For spot assays, overnight cultures were back-diluted to 0.2 OD/mL and allowed to reach log phase (∼0.8-1 OD/mL). The culture was then serially diluted in MilliQ (five five-fold dilutions), starting at 0.5 OD/mL. 2 μL of each dilution was spotted onto the desired plate. Plates were allowed to incubate 3 days at 30 °C before imaging.

### Inducible plasmid amplification experiments

For strains involving inducible plasmid amplification with *MLP1-AID* (Figures 5-6), we used the following growth protocol to achieve sufficient amplification but prevent plasmid loss. Overnight cultures were back-diluted to 0.02 OD/mL in YPD cultures supplemented with 50 μM CuSO_4_ and 10 μM 5-Ph-IAA (MedChemExpress) to begin inducing *MLP1-AID* degradation. The samples were then allowed to reach saturation (∼10 generations), before being back-diluted again to 0.02 OD/mL in YPD + CuSO_4_ + 5-Ph-IAA. After ∼18 more hours of growth (∼38 hours of depletion), the cultures reached between 1-10 OD/mL (∼6-9 generations) depending on the relative sickness of the strains. At this time point, we estimate that the plasmid copy number is ∼10x normal for *MLP1-AID mlp2Δ* and ∼30-40x normal for *MLP1-AID mlp2Δ mrc1Δ*. These cultures were then used as desired, with supplementation of CuSO_4_ and 5-Ph-IAA for the duration of the experiment. We note that an extended 96-hour depletion was performed for Figure 5F, in which cells were back-diluted every ∼24 hours after reaching saturation.

### qPCR

DNA was extracted from a frozen cell pellet according to a previously published protocol^48^. Unless otherwise noted, cell pellets were collected from SC cultures grown to saturation. Two primer sets were used for each sample: one specific to the 2μ plasmid (oGK254 and oGK255) and one specific to a genomic locus (oGK258 and oGK259). Each reaction was performed in triplicate, using ∼0.02 ng of genomic DNA and the Ssofast Evagreen Supermix (BioRad, 172501). To ensure master mix quality, we calculated primer set efficiency on each plate using dilution series of known templates, confirming that both sets were between 90-110% efficient and differed in efficiency by <10%. The median Ct for each primer set was then used to derive total 2μ copy number (Figure S2A). Two strains (one MATa and one MATα) were tested per genotype. The copy number values were then normalized to the average of WT [cir+] controls included on the same plate, unless otherwise noted.

### Cell cycle experiments

For experiments involving synchronous cell cycle progression, an α-factor release protocol was used. Saturated overnight cultures were back-diluted to 0.2 OD/mL in YPD (1% yeast extract, 2% peptone, 2% glucose, 55 mg/L adenine, 22.4 mg/L uracil, and 80 mg/L tryptophan) and allowed to grow for at least one doubling (2-3 hours) at 30 °C. Cells were treated with α-factor at a concentration of 10 µg/mL for two hours to arrest cells in G1. Cells were then washed in pre-warmed YPD and resuspended in pre-warmed YPD to allow entry into the cell cycle. α-factor was added to the samples again at 40 minutes after release (once most cells had proceeded through S-phase) to prevent cell cycle re-entry.

To assess ploidy, 1 mL of culture was collected every 20 minutes, spun down, and resuspended in 70% ethanol overnight at 4 °C. Samples were then stained with Sytox Green (Life Technologies, cat# S-7020) according to a previously published protocol^70^. Around 10000 events were assessed by flow cytometry for each time point. Downstream analysis was performed in FlowJo Flow Cytometry Analysis Software. Due to plasmid over-proliferation resulting in increased ploidy staining and overlapping peaks, a gating strategy combining both side scatter area (SSC-A) and ploidy signal (GFP-A) was used to gate cells as G1/S or G2/M. Using the same fixed sample, cell cycle progression was also assessed by budding index, with at least 200 cells scored as budded or non-budded per time point. Cell cycle staging by ploidy staining and budding index agreed well (Figure S6G). We note that ploidy histograms prepared in FlowJo were gated to exclude events that would otherwise pile up on either axis. All ploidy and budding measurements were performed in triplicate.

To estimate the minimum rate at which cells must newly arrest to sustain the observed steady-state G2/M fraction, we used the following calculations. For over-proliferators, we consider a population of 100 cells with 17% arrest: 17 cells are arrested and 83 continue cycling, producing 166 daughters, for a new population of 183. Maintaining 17% arrest requires that the new population contains ∼31 arrested cells. If all 17 original arrested cells remain arrested, ∼14 of the 166 daughters (8.5%) must be newly arrested. For super-proliferators, we consider a population of 100 cells with 38% arrest: 38 cells are arrested and 62 continue cycling, producing 124 daughters, for a new population of 162. Maintaining 38% arrest requires that the new population contains ∼62 arrested cells. If all 38 original arrested cells remain arrested, ∼24 of the 124 daughters (19%) must be newly arrested. Because reversal of arrest or death of arrested cells may occur, these estimates represent lower bounds.

### Western blots

Trichloroacetic acid (TCA) extraction was used to prepare samples for Western Blotting. Samples were resuspended in 5% TCA for at least 15 minutes at 4 °C, washed with 10 mM Tris pH 8 and acetone, and allowed to dry overnight. Samples were then resuspended in protein breakage buffer (50 mM Tris-HCl pH 8.0, 1 mM EDTA, 20 mM Tris pH 9.5, 3 mM DTT, and 1x cOmplete EDTA-free protease inhibitor cocktail [Roche]), with volume adjusted according to the number of ODs harvested. The samples were pulverized with glass beads for 5 minutes using the Mini-Beadbeater-96 (BioSpec). An OD-scaled volume of 3x SDS Loading Buffer (250 mM Tris pH 6.8, 8% β-mercaptoethanol, 40% glycerol, 12% SDS, and 0.00067% bromophenol blue) was added to each sample, before incubation for 5 minutes at 95 °C.

To visualize the proteins, the samples were run on Mini-PROTEAN TGX Precast Protein Gels (Bio-Rad), with the Precision Plus Protein Dual Color Standards (Bio-Rad) ladder used to assess protein size. Different gels and running conditions were used depending on the protein visualized: (1) an Any kD gel for 90 minutes at 100V, for Rfa2-pS122; (2) a 7.5% gel for 75 minutes at 100V, for Rad53; or (3) a 4-20% gel for 90 minutes at 100V, for Hta1-pS129. The Trans-Blot Turbo System was used to transfer the blots to a nitrocellulose membrane (0.45 μm; Bio-Rad). The membranes were then visualized with Ponceau S staining (Sigma Aldrich) and blocked with Licor Intercept TBS Blocking Buffer for at least 30 minutes. The membrane was incubated overnight at 4 °C in a primary antibody solution made with Licor Intercept TBS Blocking Buffer. The following primary antibodies were used: rabbit anti-Rad53 (1:2000, Abcam #ab104232, RRID:AB_2687603); rabbit anti-Phospho-RFA2 [S122] (1:1000, ThermoFisher #600-401-447, RRID:AB_217960); rabbit anti-Histone-H2A [phospho S129] (1:1000, Abcam #ab15083, RRID:AB_301630); and mouse anti-Pgk1 (1:8000, ThermoFisher #MA5-37712, RRID:AB_2897636). The membranes were then washed with TBST (TBS with 0.1% Tween) and incubated for at least 2 hours in a secondary antibody solution made with Licor Intercept TBS Blocking Buffer with 0.1% Tween. The following secondary antibodies were used: IRDye® 800CW Donkey anti-Rabbit IgG Secondary Antibody (1:20000, Licor #926-32213, RRID:AB_621848) and IRDye® 680RD Donkey anti-Mouse IgG Secondary Antibody (1:20000, Licor #926-68072, RRID:AB_10953628). The blots were washed with TBST and TBS, then visualized using the Odyssey CLx System (Licor Biosciences).

To accurately quantify Westerns, an identical sample with high DNA damage was loaded on every blot for each replicate (120 minutes of 0.033% MMS treatment, MMS t120). To quantify Rfa2-pS122 or Hta1-p129 intensity, the signal for each sample was normalized to a loading control (Pgk1) and then to the DNA damage control sample (MMS t120). To quantify the Rad53 phosphoshift, two measurements were made for each sample: (1) the entire Rad53 signal, quantified with a larger box; and (2) the non-phosphoshifted Rad53 signal, quantified with a smaller box (1/4^th^ the size). The phosphoshift was calculated by subtracting the non-phosphoshifted signal from the total Rad53 signal, then normalizing it to the MMS t120 sample. All values were normalized to the background intensity for each membrane. Western measurements were performed in triplicate, except Hta1-phosphoS129 at 0 minutes for yGK945 (*mlp1Δ mlp2Δ* [cir0]), since a large aberration prevented quantification of one replicate. All quantification was performed using FIJI (RRID:SCR_002285)^71^. For Rfa2-phosphoS122, we quantified a different blot than the one included in Figure S8B for yGK1352 and yGK1356: both blots had the same samples, but the blot used for quantification had better signal-to-background ratio and the blot used for image preparation had more well-defined bands.

### Fluorescence Microscopy

For live-cell imaging, overnight cultures were back-diluted to 0.2 OD/mL in YPD and allowed to grow until log phase. Immediately prior to imaging, 500 µL of cells were then harvested by centrifugation at 1900xg for 2 minute and then resuspended in 40-50 µL SC. A small volume of cells (∼0.5 µL) was then put on a microscope slide and imaged within <1 hour at 22 °C. When strains required auxin depletion, both YPD and SC were supplemented with 50 µM CuSO_4_ and 10 µM 5-Ph-IAA. All microscopy was performed using the DeltaVision Ultra microscope with a 100x/1.4 PlanApo N oil-immersion objective (Olympus). The following filter settings were used: GFP (10% transmission, 0.025s exposure; EX: 475/28, EM: 523/36), mCherry (10% transmission, 0.025s exposure; EX: 575/25, EM: 632/60), and POL (32% transmission, 0.1s exposure). Images were acquired every 0.5 µm over 8 µm total, then deconvolved and z-projected prior to quantification. All images using the same fluorescently-tagged proteins are scaled identically for GFP and mCherry but are scaled individually for POL.

Image analysis and quantification was performed in FIJI^71^. To quantify cell cycle staging, a modified budding index was used to classify cells into three categories: no bud, small bud (<1/3 mother cell volume), or large bud (>1/3 mother cell volume). When ambiguous, we differentiated large-budded cells and recently divided cells by using histone and/or nuclear pore complex signal to determine whether nuclei were still attached or completely separated. To quantify DNA damage using Rad52-GFP, any foci that were strongly above the background nuclear fluorescence were counted. Any cells with over five foci were input as “6” when calculating the average number of foci due to difficulty accurately counting foci above this threshold. To quantify abnormal nuclear morphology using Nup170-GFP and Htb1-mCherry, two different classes were scored: (1) discrete Htb1-mCherry fragments localized outside of the nucleus without associated Nup170-GFP signal (“non-nuclear DNA”), and (2) discrete Htb1-mCherry fragments localized outside the nucleus with associated Nup170-GFP signal (“nuclear fragmentation”). Cells exhibiting both aberrations were assigned to a third category (“both”). At least 200 cells (across all cell cycle stages) were scored per genotype for each replicate. All microscopy experiments were performed in triplicate.

### Whole-genome sequencing

Whole-genome sequencing was performed by SeqCenter (Pittsburgh, PA). In brief, DNA extraction was performed from a patch of cells grown on a YPD plate, using the ZymoBIOMICS™ DNA Miniprep Kit (Zymo Research). Illumina sequencing libraries were prepared using the tagmentation-based and PCR-based Illumina DNA Prep kit and custom IDT 10bp unique dual indices with a target insert size of 280 bp. Sequencing was performed on an Illumina NovaSeq X Plus sequencer, producing 2x151bp paired-end reads. Two strains (one MATa and MATα) were sequenced per genotype.

Demultiplexing, quality control and adapter trimming was performed with bcl-convert (v4.2.4). The bwa mem algorithm^72^ (version 0.7.18 with default parameters) was then used to map reads to a reference genome comprising the yeast genome sequence (R64, NCBI GCF_000146045.2), the 2-micron sequence (J01347.1), and an engineered plasmid sequence used for other parts of this study (pGK26). The deepTools bamCoverage tool^73^ (version 3.5.4, parameters “--binSize 1 --extendReads”) was then used to calculate per-base fragment coverage, which we read into R for further analysis using custom code, utilizing Bioconductor packages^74^. To estimate 2-micron copy number per haploid genome, we divided the median per-base fragment coverage on the 2-micron reference sequence by the median per-base fragment coverage across all bases of the 16 yeast chromosomes and compared that value to copy number estimates reported for 667 2-micron-positive yeast strains by Peter et al., 2018^19^ in their Table S1.

To estimate plasmid burden at the DNA level for WT and *mlp1Δ mlp2Δ* cells, we simply counted all reads mapping to the 2-micron plasmid and divided by the total number of reads mapping to the *S. cerevisiae* reference genome assembly (which includes the mitochondrial genome) and to the 2-micron plasmid. We do not have DNA-sequencing data for *MLP1-AID mlp2Δ mrc1Δ* cells: for this datapoint, we used our qPCR estimate of copy number to infer plasmid burden, making the following assumptions: (1) the true total size of the haploid yeast chromosomes is ∼13.8 Mbp (while the total size in the R64 reference assembly is ∼12.1 Mbp, it contains only two copies of the 9.1 kb rDNA repeat unit; our data indicates our strains contain ∼200 copies of this repeat unit, yielding ∼1.7 Mbp extra DNA per cell); and (2) the mitochondrial genome (∼86 kb in the reference genome) has copy number ∼3.2x (the median coverage observed in our WT data; we note however that coverage on the mitochondrial genome is very variable, likely due to repetitive elements and unusual GC content).

### RNA sequencing

Overnight cultures of cells were back-diluted to 0.2 OD/mL in YPD and allowed to reach 0.8-1.2 OD/mL (2-2.5 doublings). Cell pellets (10 ODs total) were harvested by centrifugation and frozen at -80 °C. Collection was performed in triplicate for each strain. To perform RNA extraction, the Ambion RiboPure RNA Purification Kit for yeast (ThermoFisher) was used. *Schizosaccharomyces pombe* cells were added at an 8:1 (*S. cerevisiae* : *S. pombe*) ratio based on OD, prior to extraction, as a spike-in control. In cases where the initial RNA purification was not sufficiently clean, a secondary cleanup was performed using RNA Clean and Concentrator Kit (RCC-5, Zymo Research). RNA samples were sent to Novogene for library preparation and sequencing. Library preparation (poly-A + non-directional) was performed using the VAHTS Universal V10 RNA-seq Library Prep Kit for Illumina (Vazyme, NR606-01); sequencing was performed using the NovaSeq X Plus series (PE150).

Reads were mapped to the reference genome using the STAR algorithm^75^ (version 2.7.11b, parameters: --outMultimapperOrder Random --outSAMmultNmax 1 --twopassMode Basic --outSAMattributes NH HI AS NM nM XS --outFilterScoreMinOverLread 0.3 --outFilterMatchNminOverLread 0.3). The reference genome comprised the yeast genome sequence (R64, NCBI GCF_000146045.2), the 2-micron sequence (J01347.1), and the genome sequence of *S. pombe* (NCBI GCF_000002945.2). We counted read pairs mapping to each gene using the htseq-count algorithm^76^ (version 0.11.3, parameters: --stranded=no --nonunique=all --order=pos --a=-1), where gene annotations were provided in a gtf file containing combined annotations from *S. cerevisiae* (Genbank annotations: GCF_000146045.2), the 2-micron plasmid (Genbank annotations: J01347.1), and *S. pombe* (Genbank annotations: GCF_000002945.2).

All further analysis was performed in R using Bioconductor packages. The output of htseq-count was read in to construct a count matrix; we immediately eliminated *S. pombe* genes from further consideration. To estimate the plasmid burden in each sample at the transcript level, we simply calculated the total number of RNA-seq read pairs mapping to any of the four 2-micron genes and divided by the total number of RNA-seq read pairs mapping to any *S. cerevisiae* gene and to the 2-micron genes. To obtain RNA-seq abundance estimates (e.g. Figure S1E), we used the “counts” function of the DESeq2 package^77^, with option “normalized=TRUE”.

Statistical analysis of differential expression was performed as follows. For each comparison ([cir+] versus [cir0] in each genotype), we first performed non-specific filtering, removing any gene that did not have >=10 read pairs in at least 3 of the 6 samples being compared. We then used the DESeq2 package^77^ to estimate log_2_-fold changes and to perform statistical testing (using the independentFiltering=FALSE option, as DESeq2’s independent filtering method did not perform well for some of our comparisons). We used thresholds of adjusted p-value <= 0.1 and absolute log_2_(fold-change) >= log_2_(1.5) to assign differential expression.

We compared the expression changes we observed by RNA-seq to the “Deletome” collection of published microarray expression measurements of mutant yeast strains^40^. We used microarray data from only the 703 ‘responsive’ mutants that showed transcriptional changes, where microarray reporters that vary even among WT strains were excluded (file deleteome_responsive_mutants_ex_wt_var_controls.txt downloaded on June 17, 2026, from https://deleteome.holstegelab.nl/). We parsed this file to obtain ‘M’ values (log-scaled expression changes) for each gene in each mutant and used additional gene name lookup tools to convert some outdated gene or mutant IDs to gene IDs that match the annotation dataset used in our RNA-seq analysis. We excluded genes annotated as ‘dubious’, and for genes that had multiple reporters on the microarray, we arbitrarily selected a single reporter. After these data cleanup steps, we compared microarray expression changes with our RNA-seq estimates, calculating the Pearson correlation against each microarray mutant.

We used Gene Set Enrichment Analysis^78^ implemented in the clusterProfiler package^79^ to look for functionally enriched Gene Ontology (GO) categories among the genes most changed in our RNA-seq analysis, and among the Deleteome mutants whose expression profiles correlated most closely with our mutants. This analysis used GO annotations provided in the org.Sc.sgd.db package (version 3.22.0). As input data for RNA-seq analysis, we used DESeq2’s Wald statistic, and for the correlated mutants we used the Pearson correlation metric. We report results for only the Biological Process (BP) ontology - the CC (Cellular Component) and MF (Molecular Function) ontologies also contained enriched categories, but these were not particularly informative.

The dataset used for analysis of the Environmental Stress Response (ESR) was obtained from the Gasch lab’s website (https://gasch.genetics.wisc.edu/esr/)^80^ on Nov. 12, 2026 (file name ESR_clusters_UPDATED_2017-FORPUBLICATION.xlsx), parsed in R, and simplified to classify ESR genes into only two categories, iESR (induced) and rESR (repressed).

### Whole-cell proteomics

Overnight cultures of cells were back-diluted to 0.2 OD/mL in YPD and allowed to reach 0.8-1.2 OD/mL (2-2.5 doublings). Cell pellets (∼20-25 ODs total) were spun down at 4 °C, washed in 1 mM phenylmethylsulfonyl fluoride (PMSF) dissolved in MilliQ, spun down again, washed in 1 mM PMSF dissolved in Buffer H0.15 (25 mM HEPES-KOH pH 8.0, 150 mM KCl, 2 mM MgCl2, 0.1 mM EDTA-KOH, pH 8.0, 0.5 mM EGTA-KOH, pH 8.0, 15% glycerol, 0.1 % NP-40), and then flash frozen. Collection was performed in triplicate for each strain.

To perform protein extraction, the cells were resuspended in Buffer H0.15 supplemented with 1 mM PMSF, 20 μg/mL leupeptin, 20 μg/mL pepstatin A, 20 μg/mL chymostatin, 200 nM microcystin LR, 1 mM sodium pyrophosphate, 2 mM sodium-beta-glycerophosphate, 100 μM sodium orthovanadate, and 5 mM sodium fluoride. Glass beads (∼100 uL) were added to the sample, and the sample was bead-beat for five cycles (35 second on, 2 minutes off). A hole was made in the bottom of the tube, and the sample was spun into new tube to remove glass beads. The sample was then centrifuged for 15 minutes at 20000xg before transferring supernatant to a new tube. All protein extraction steps were performed at 4 °C.

The samples were then analyzed by label-free data independent acquisition (DIA) mass spectrometry. Protein solutions (20 μg) were reduced with TCEP (10 mM final) at ambient room temperature for 15 min with mixing. Samples were alkylated with 2-chloroacetamide (20 mM final) and incubated in the dark at ambient temperature for 30 min with mixing. Samples were loaded onto S-Trap micro spin columns (Protifi, Fairport, NY) and washed and prepared according to the manufacturer. Trypsin was added to the spin column (500 ng) and incubated at 37 °C in a moist environment overnight. Samples were spun down in a microfuge, and the eluents were collected according to the manufacturer. The eluted peptides were dried using a speed vac.

Dried peptides were brought up in 2% acetonitrile in 0.1% formic acid and analyzed (1 µg) by LC/ESI MS/MS with a Thermo Scientific Vanquish Neo UHPLC (Thermo Scientific, Waltham, MA) coupled to an Orbitrap Astral Zoom with FAIMS Pro Duo (Thermo Scientific, Waltham, MA) mass spectrometer. In-line desalting was accomplished using a reversed-phase PepMap Neo Trap Cartridge C18 (300 μm × 5 mm; 5-μm, 100 Å C18 resin; Thermo Scientific, Waltham, MA), followed by peptide separations on a reversed-phase column (75 μm × 270 mm) packed with ReproSil-Pur C18AQ (3-μm 120 Å resin; Dr. Maisch, Baden-Würtemburg, Germany) directly mounted on the electrospray ion source. A 44-minute gradient from 8% to 30% B (80% acetonitrile in 0.1% formic acid/water) at a flow rate of 300 nL/minute was used for chromatographic separations. LC/MS/MS data were collected using data independent acquisition methods with the MS survey scans detected in the Orbitrap at 240,000 resolution, a full scan range of 380 to 980 m/z, and AGC set to 5e6. MS/MS spectra were collected at a resolution of 80,000 at m/z 524 with 300 windows at 2 Th. Fragment ions were detected in Astral Zoom using HCD activation normalized collision energy set to 25%.

Data analysis was performed using Spectronaut v21 (Biognosys AG, Switzerland). The data were searched against a yeast proteome (SGDyeast_20080728.fasta), and common contaminants (0602_Universal_Contaminants.fasta) using a directDIA approach. Searches were performed with settings for the proteolytic enzyme trypsin. Maximum missed cleavages were set to 2. Dynamic peptide modifications included oxidation (+15.995 Da on M). Dynamic modifications on the protein terminus included acetyl (+42.011 Da on N-terminus), and static modification carbamidomethyl (+57.021 on C). Default Pulsar search settings were used for all other parameters.

Statistical analysis was performed in R. Raw quantitative data were normalized to the median non-zero intensity across samples. Missing values were replaced by 0. For each genotype, we compared the three [cir+] samples with the three [cir0] samples. We first performed non-specific filtering to remove low-abundance proteins from consideration, ignoring any protein that was detected in fewer than 3/6 samples in each analysis. We performed a t-test on each remaining protein, assuming equal variance, and corrected each p-value for multiple hypothesis testing using the Benjamini-Hochberg method^81^. We obtained an estimate of log_2_-fold change for each protein by taking the median abundance of the [cir+] or [cir0] samples, adding a pseudocount of 500 to each median, and dividing the [cir+] value by the [cir0] value. We chose a pseudocount value of 500 because it is close to the apparent detection threshold in this experiment, and it avoids extreme log ratios caused by 0 values. We used thresholds of adjusted p-value <= 0.1 and absolute log_2_(fold-change) >= log(1.5) to assign differential protein abundance.

A small minority of protein abundance values (n=48) each represented a group of paralogs that could not be distinguished in this experiment, rather than individually encoded proteins. For analyses that rely solely on proteomics data, we kept these groups intact. To compare protein abundance with RNA levels and for analysis of the ESR response, we needed individual protein IDs: we split each group and arbitrarily chose a single representative member. In 47/48 cases, all group members had concordant ESR status.

### <u>Sa</u>turated transposon <u>a</u>nalysis in <u>y</u>east (SATAY)

To generate transposon libraries in different genetic backgrounds, we utilized a modified <u>Sa</u>turated <u>T</u>ransposon <u>A</u>nalysis in <u>Y</u>east protocol (Figure S4)^46–48^. In brief, we transformed the transposition plasmid (pGK26, also called pBK549; Figure S4A) into each strain and selected mutants with low but detectable initial ADE+ colony formation. We inoculated 100 mL SD – URA + 0.2% glucose + 2% raffinose cultures at ∼0.05 OD/mL to grow up cells with the transposition plasmid. After the cultures reached saturation, we inoculated 100 mL SD – ADE + 2% galactose cultures at 8 OD/mL, since the previously published protocol (SD – URA + 2% galactose at 0.2 OD/mL) did not yield efficient transposition in our hands (Figure S4B). Transposition was allowed to proceed for ∼64 hours, which resulted in an increase from ≤ ∼0.001% ADE+ cells/mL to ∼1-20% ADE+ cells/mL. To select for plasmid containing cells, we reseeded the cultures at 0.2 OD/mL in 2 L of SD-ADE + 2% glucose (between 4*10^7^ to 5*10^8^ ADE+ cells) and allowed growth to saturation, such that between 60-100% of cells were ADE+ by the end of this outgrowth step (∼8-10 generations for the ADE+ cells). To allow for additional selection, we performed further iterative inoculation at 0.2 OD/mL in 500 mL SD – ADE + 2% glucose (∼6-10*10^8^ ADE+ cells) and allowed growth to 5 OD/mL (∼5 generations per iteration). We allowed outgrowth of all libraries for ∼20 generations total.

We used three independent *ADE2*-deletion strains for library generation in each genetic background of interest (WT [cir0], WT [cir+], *mlp1Δ mlp2Δ* [cir0], *mlp1Δ mlp2Δ* [cir+]; Figure S4C) to minimize the effect of confounding background mutations. We note that the [cir0] and [cir+] libraries of each genotype were generated at the same time, but due to the labor-intensive process of library generation, the WT and *mlp1Δ mlp2Δ* libraries were generated at different times. All 14 independent libraries exhibited similar transposition efficiency (Figure S4D). We harvested 50 mL of cells at four time points: immediately post-transposition (“pre”), after the reseed culture (“t0”, the time point used in previous protocols), after 10 generations of outgrowth (“t10”), and after 20 generations of outgrowth (“t20”). We note that the “pre” timepoint is earlier than sampled in previous SATAY-based approaches, allowing us to get a sense of transposition with minimal selection occurring.

Library preparation was performed as previously reported, with minor modifications (Figure S4E)^46–48^. DNA was extracted from each pellet, yielding ∼20-60 µg DNA as quantified by gel electrophoresis. 5 µg was then digested with 100 units of either DpnII (NEB #R0543L) or NlaIII (NEB #R0125L) at 37 °C for 16 hours to linearize the genome. The DNA was then circularized with 50 Weiss Units of T4 Ligase (Thermo Scientific #EL0011) at 22 °C for 6 hours. For the “pre” samples, since the vast majority of MiniDs transposons were still in untransposed plasmids, we split each sample to perform a secondary digestion with 100 units of either MfeI-HF (NEB #R3589L) or StuI (NEB #R0187L) at 37 °C for 16 hours, which should linearize fragments corresponding to the un-transposed plasmid. PCRs were then performed using primers binding to the MiniDs transposon with Illumina adaptors and indexes (F primer: oGK9; R primers [with indices]: oGK201-238) using 2x Taq (NEB #M0270L). Reactions were split 12 ways (100 uL each) and went through 25 cycles of amplification (annealing temperature: 4 °C; elongation time: 3 minutes). Samples were then pooled and sequenced using the Illumina NextSeq platform with a sequencing primer (oGK11) and indexing primer (oGK200).

For computational analysis, reads corresponding to the untransposed plasmid were discarded and the remaining reads were trimmed with Cutadapt^82^ (version 4.1) based on the restriction enzyme used. These reads were then mapped to non-repetitive regions of the budding yeast genome using BWA-backtrack^83^ (version 0.7.17). At least 20 million reads were acquired per sample and timepoint. Individual transposition sites were then defined in R and combined across enzymes. Statistics are available for all 56 libraries (four genotypes x 3-4 libraries per genotype x 4 time points) in Table S7. All libraries had starting reasonable complexity (1.5*10^5^ - 2.9*10^5^ insertions in each “pre” library; 6.2*10^5^ - 7.2*10^5^ insertions when pooled across genotype) and exhibited no major bottlenecking during selection (Figure S4F). We note that, despite transposition taking place in -ADE media, we did not observe significant jackpotting of early transposants (Figure S4G). Further, different regions (essential, non-essential, intergenic) exhibited expected changes in insertion density during the outgrowth experiment (Figure S4H). For all plots displaying transposon insertions in a specific gene, libraries were combined across genotype and peaks depict number of reads mapping to each insertion site after normalization for total number of reads.

To identify genes that had a 2-micron-dependent effect on fitness, three different approaches were used (Figure S4I): fitness-based, tn5gaps, and site counts. Each approach is described in more detail below. For all three methods, we considered only sites in the middle 90% of the gene body, because insertions in the first 5% and last 5% of a gene often do not disrupt function. To increase confidence in our hits, we only looked at genes that were called as statistically significant by at least two of these three methods.

(1) Fitness-based method: The number of reads mapping to each site detected was first normalized so that read counts for every sample summed to 20 million (10 million for the DpnII sequencing library and 10 million for the NlaIII sequencing library). For every pairwise combination (’interval’) of the four timepoints, we then calculated per-site fitness metrics as follows: we filtered out any site with <4 normalized counts in both timepoints under consideration, we added pseudocounts of 1 to be more conservative about low frequency sites, and we calculated fitness following the equation given by van Opijnen et al., 2009^84^. For each library in each time interval, we then further normalized the per-site fitness metrics to set the median fitness of sites in intergenic regions to 1 (the vast majority of intergenic sites should be selectively neutral: this adjusts for each library’s population dynamics). For each gene region (ORF without any intron regions and the first and last 5% of base pairs), we then used a Wilcoxon test to compare fitness in [cir+] libraries with fitness in [cir0] libraries, correcting each p-value for multiple hypothesis testing using the Benjamini-Hochberg method. We also collected median fitness over all sites in each gene region in [cir+] and [cir0] libraries and calculated the difference between those medians. We considered a gene a ‘hit’ in the fitness analysis if (in any time interval) the adjusted p-value was <0.1 and the absolute difference in fitness between [cir+] and [cir0] libraries was >=0.1.

(2) tn5gaps method: Large insertion-free regions that were specific to a genotype were identified, using the tn5gaps algorithm (parameters: -m 2 -r Sum -iN 5 -iC 5)^85^ from the TRANSIT package (version 3.3.13)^86^. The TRANSIT package was designed for bacterial TnSeq data, so can only analyze a single reference chromosome: we therefore transformed insertion site and gene coordinates as if all 16 yeast chromosomes were fused into one linear sequence before running TRANSIT. In this analysis, introns were ignored. While tn5gaps provides an ad hoc p-value in its output, we found the most useful parameter it reports to be the ‘run length in gene’ statistic - the length of the insertion-free region within each gene region. We used the following arbitrary criteria to select candidate genes when comparing cir+ and cir0 samples: run length >= 500bp in either [cir0] or [cir+] samples, and ratio of run lengths ([cir+]/[cir0]) of >=4x or <=0.25x.

(3) Site counts method: We counted the number of transposons mapping to each gene region (ORF without any intron regions and the first and last 5% of base pairs) in each transposon library at each time points. We calculated the log2 ratio of site counts ([cir+]/[cir0]) after adding a pseudocount of 1. To identify candidate genes, we considered only genes that (at any timepoint) had >= 30 sites in either the [cir+] or the [cir0] combined libraries, with a log_2_ ratio indicating a >= 3-fold difference in number of sites.

### Population model of 2μ maintenance

We modelled a yeast population as two cell types: plasmid carriers ([cir+]) and plasmid-free ([cir0]) cells. Plasmid-free cells divide at rate *b* and carriers at the reduced rate *b*(1 − *c*), where *c* is the growth cost of carrying 2μ. With probability *μ*, a carrier division produces one plasmid-free daughter (plasmid loss). Mating can re-introduce the plasmid: each cell mates with a random partner at rate *m*, and a mating between a carrier and a plasmid-free cell converts the plasmid-free cell into a carrier. With the relative transmission rate *ρ* = *m*/*b* and time measured in population doublings *G*, the carrier fraction *x* follows

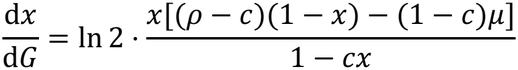

Without mating (*ρ* = 0), carriers always decline. With mating, 2μ persists only if *ρ* > *c* + (1 − *c*)*μ*, at the stable equilibrium *x*^∗^ = 1 − [(1 − *c*)*μ*]/(*ρ* − *c*).

We used *μ* = 10^−4^ per carrier division as a reference loss probability, informed by the order of magnitude reported for native 2μ in haploid cells^17^ and *μ* = 10^−6^ as an illustrative 100-fold lower-loss scenario. For analyses with mating, we explored *ρ* from 10^−6^ to 10^−2^, using reported sexual and outcrossing frequencies^36,37^ as order-of-magnitude context. Full model derivation, parameter choices and additional results are given in Supplemental Note 1.

### Statistics and figure preparation

For all genomics experiments, statistical details can be found in their respective R notebooks on Github. For all other experiments, statistics were performed using Prism 11. The details of the statistical tests performed can be found in Table S3. The following p-value definitions are used: *, P < 0.05; **, P < 0.01; ***, P < 0.001; and ****, P < 0.0001. Throughout the figures, mean and standard error are used to summarize replicates unless indicated otherwise.

