## Supplemental Legends for "Dysregulation of a native eukaryotic plasmid reveals host factors required for surviving high ecDNA burden"

**Supplemental Table 1. Strains, primers, plasmids, and geneblocks.**

**Supplemental Table 2. Strains used in each panel.**

**Supplemental Table 3. Statistics performed in Prism.**

**Supplemental Table 4. RNA-seq results.** Statistical comparisons between [cir+] and [cir0] strains, in addition to raw read counts for all RNA-seq experiments.

**Supplemental Table 5. RNA-seq correlation scores.** Correlations between select RNA-seq data and microarray data for 703 deletions.[1]

**Supplemental Table 6. Whole-cell proteomics results.** Statistical comparisons between [cir+] and [cir0] strains, in addition to normalized peptide counts for all mass spec experiments.

**Supplemental Table 7. SATAY library statistics.** Number of reads and sites in individual and pooled libraries.

**Supplemental Table 8. SATAY candidate table.** A list of all genes with annotations indicating whether they were detected as having a plasmid-dependent effect by our three statistical methods.

### ***Supplemental Figures***

**Supplemental Figure 1. Additional genotyping and phenotyping of [cir0] and [cir+] strains, related to Figure 1.**

**(A)** Loss of the 2-micron (2μ) plasmid confirmed by PCR using three primer sets: two corresponding to the 2μ plasmid (depicted in red and orange) and one corresponding to a genomic locus (*ADE2*). **(B)** Schematic of the flow cytometry-based competition assay used to determine strain fitness. In brief, a reporter strain (matched for mating type and/or ploidy) containing a strongly expressed GFP protein ($P_{ACT1}$-*GFP*) was mixed 50:50 with a strain of the desired genotype. The proportions of GFP-negative cells at the start (t0) and after ~20 generations (t20) were used to derive fitness per generation relative to the reporter strain. **(C)** Competitive fitness measurements of haploid and diploid strains in SC at 30C, normalized to the mean [cir0] fitness matched for ploidy. **(D)** Competitive fitness measurements of haploid and diploid strains in YPD at 30 °C, normalized to the mean [cir0] fitness matched for ploidy. **(E)** Correlation between RNA levels (as measured by RNA-seq) and protein levels (as measured by DIA mass spectrometry) for WT [cir+] cells.

**Supplemental Figure 2. Additional analysis of strains with elevated plasmid copy number, related to Figure 2.**

**(A)** Schematic of the qPCR set-up used to quantify plasmid copy number. 2μ copy number was derived from the cycle threshold (Ct) of a primer set specific to the plasmid and a primer set specific to the genome. **(B)** Correlation between 2μ copy number as measured by qPCR (samples were collected from saturated YPD cultures) and by whole-genome sequencing (samples were collected from patches on a YPD plate) for WT and restriction factor mutant (*mlp1Δ mlp2Δ*) cells. **(C)** Plasmid copy number in a restriction factor mutant (*mlp1Δ mlp2Δ*, this study) as measured by whole-genome sequencing, relative to the copy number distribution observed in 667 [cir+] strains[2]. Solid line = median; dashed line = mean. **(D)** Competitive fitness estimates for different restriction factor mutants with or without the 2μ plasmid, normalized to the WT [cir0] fitness matched for mating type. Note that the *siz1Δ, siz2Δ*, and *siz1Δ siz2Δ* competitions, with their own controls, were completed on a different day than the other restriction factor competitions. **(E)** GSEA of genes upregulated or downregulated in a plasmid-dependent manner in *mlp1Δ mlp2Δ* cells. The top five GO biological process categories are shown for each. **(F)** Protein levels in *mlp1Δ mlp2Δ* [cir0] and [cir+] cells measured by DIA mass spectrometry, averaged across triplicates. Significantly changed genes ($p_{adj} < 0.1$, $|\text{fold-change}| > 1.5$) are colored, with the number of differentially regulated host genes indicated. **(G)** Plasmid-dependent changes in mRNA versus protein levels for *MLP1-AID mlp2Δ mrc1Δ* cells, averaged across triplicates. Dots are colored to indicate significance as assessed by each assay and the assays’ agreement. **(H)** Proof of concept for the approach in Figure 2G, showing that RNA-seq data for *rsc2Δ* correlates best with the microarray data for that same deletion. **(I)** Plasmid-dependent gene expression differences in WT cells were correlated with the microarray expression profiles of 703 deletions[1]. No genes had a correlation of $r > 0.2$.

**Supplemental Figure 3. Supporting data for elevated plasmid levels resulting in DNA damage and G2/M arrest, related to Figure 3.**

**(A)** Representative ploidy profiles for WT and restriction factor mutants (*mlp1Δ mlp2Δ*) with or without the 2μ plasmid going through mitosis. Samples were collected every 20 minutes following α-factor release. **(B)** Cell cycle progression (% of G2/M cells) as assessed by flow cytometry, for the genotypes in (A). **(C)** Cell cycle progression as assessed by budding index, for the genotypes in (A). For (B-C), both (left) raw values and (right) normalized values for cycling cells are displayed. **(D-F)** Representative Western blots depicting validation of DNA damage antibodies by treatment of WT [cir0] cells with genotoxic agents, either 200 mM hydroxyurea (HU) or 0.033% methyl methanesulfonate (MMS). Pgk1 was used as a loading control. **(D)** Rad53, **(E)** Rfa2-pS122, **(F)** γH2A (Hta1/2-pS129). **(G)** Quantification of blots in (D-F). See Methods for details. **(H)** *mlp1Δ mlp2Δ* [cir+] cells with Rad52-GFP and Htb1-mCherry exhibiting severe DNA damage (3+ foci). Scale bar, 5μm. **(I)** Quantification of the proportion of cells with Rad52 foci at different cell cycle stages, for the strains imaged in Figure 3H-I. **(J)** Quantification of the average number of Rad52 foci at different cell cycle stages, for the strains imaged in Figure 3H-I.

**Supplemental Figure 4. Details on the transposon mutagenesis screen performed for plasmid over-proliferation survival factors, related to Figure 4.**

**(A)** Schematic of the transposon mutagenesis plasmid used (pGK26, also known as pBK549)[3]. When un-transposed, the *ADE2* gene on the plasmid is disrupted by a MiniDs transposon. Upon induction of MiniDs transposition by the Ac transposase, the *ADE2* gene can be repaired by a template present on the same plasmid. **(B)** Optimization of transposon mutagenesis using three different conditions: 0.2 OD/mL in SC – URA + 2% galactose (the previously published protocol[3]), 8 OD/mL in SC – URA + 2% galactose, and 8 OD/mL in SC – ADE + 2% galactose. Two plasmid transformants were tested for each condition. At different time points up to 170 hours, OD600 was measured and cells were plated on SC-ADE and SC. The following measurements are displayed: transposition efficiency (% ADE+ = # of SC-ADE colonies / # of SC colonies), culture density (OD600), and viability (# of SC colonies / # of expected colonies based on OD; 1 OD = $10^7$ cells). Dashed lines depict the starting and ending % ADE+ using the previously published protocol. **(C)** Schematic depicting SATAY library construction using three independently generated strains for each genotype. **(D)** Transposition efficiency (% ADE+ colonies) for the libraries used in this paper. The genotypes are colored in (C), with the dashed lines corresponding to previously reported starting and ending levels[3]. **(E)** Schematic of the library preparation protocol used to perform sequencing[3–5]. For the “pre” libraries, since the majority of cells contained un-transposed plasmids, an additional digestion step with MfeI or StuI was added to linearize these fragments prior to PCR. **(F)** Library complexity at different stages of outgrowth. (Top) The mean number of unique transposants in individual libraries for each genotype, with standard error depicted as a shaded range. (Bottom) The total number of unique transposants for each genotype, with individual replicates combined. **(G)** The % of reads contributed by the top

1000 sites mapping to the host genome in our libraries compared to previously published libraries[3]. **(H)** Insertion density in different region types across the outgrowth experiment for the pooled WT [cir+] library for essential genes (dark gray), non-essential genes (gray), and intergenic regions (light gray). Dots = median insertion density. **(I)** Schematic depicting the computational analyses performed to identify genes that exhibit genotype-specific fitness differences. (1) Site-level fitness: the number of reads mapping to each transposon was compared across different time points; genes were of interest when sites exhibited coordinated fitness changes in specific genotypes. (2) Transposon-free gaps: genes were of interest when long transposon-free stretches were present in specific genotypes at any time point. (3) Site number: genes were of interest when insertion site number was significantly higher or lower in specific genotypes at any time point.

**Supplemental Figure 5. Validation of additional hits from the transposon mutagenesis screen for plasmid over-proliferation survival factors, related to Figure 4. (A-D)** Representative tetrad dissections of query gene deletion [cir0] and [cir+] strains crossed to a *mlp1Δ mlp2Δ* [cir0] strain. Magenta boxes mark triple mutants**.** The following query genes were tested: **(A)** *rco1Δ,* **(B)** *cac2Δ*, **(C)** *bre2Δ*, and **(D)** *yor342cΔ*. Note that the [cir0] and [cir+] dissections for (D) were performed on different days. **(E-H)** Validation data for six candidates identified by SATAY: *eaf3Δ*, *mrc1Δ*, *rco1Δ*, *cac2Δ*, *bre2Δ,* and *yor342cΔ*. For each query gene (*geneX*), two strains (MATa and MATα) were generated with four different genotypes: *geneXΔ* [cir0], *geneXΔ* [cir+], *geneXΔ mlp1Δ mlp2Δ* [cir0], and *geneXΔ mlp1Δ mlp2Δ* [cir+]. We measured competitive fitness for all strains (normalized to a WT [cir0] control) and plasmid copy number for all [cir+] strains (normalized to a WT [cir+] control). Each set of four genotypes for a given mating type and query gene were performed on the same day, along with controls; since the control strains (WT [cir0], WT [cir+], *mlp1Δ mlp2Δ* [cir0], *mlp1Δ mlp2Δ* [cir+]) were each measured many times, the mean for each strain is displayed and used for statistics. For each graph, the mean for WT control strains is indicated by a dashed light gray line and, when relevant, the mean for *mlp1Δ mlp2Δ* control strains is indicated by a dashed dark gray line. **(E)** Competitive fitness estimates for all query gene deletion strains. **(F)** (Top) Estimated 2μ copy number and (bottom) estimated plasmid burden (plasmid burden = fitness of *geneXΔ* [cir0] – fitness of *geneXΔ* [cir+]) for each query gene deletion in an otherwise wild-type background. **(G)** Estimated cost of the *mlp1Δ mlp2Δ* deletion for each query gene (Mlp burden = fitness of *geneXΔ* [cir0] - fitness of *geneXΔ mlp1Δ mlp2Δ* [cir0]). **(H)** (Top) Estimated 2μ copy number and (bottom) estimated plasmid burden (plasmid burden = fitness of *geneXΔ mlp1Δ mlp2Δ* [cir0] – fitness of *geneXΔ mlp1Δ mlp2Δ* [cir+]) for each query gene deletion in an *mlp1Δ mlp2Δ* background.

**Supplemental Figure 6. Additional data supporting the replication fork protection complex (FPC) safeguarding cell health by preventing plasmid super-proliferation, related to Figures 5 and 6. (A)** Ploidy profiles of *MLP1-AID mlp2Δ* [cir+] or *MLP1-AID mlp2Δ mrc1Δ* [cir+] strains upon extended *MLP1-AID* depletion, related to Figure 5F. **(B)** The increase in DNA content in [cir+] cells relative to [cir0] cells for cells in G1 (0 minutes after α-factor release) or G2/M (60 minutes) for *MLP1-AID mlp2Δ* and *MLP1-AID mlp2Δ mrc1Δ* cells. **(C-D)** Contour plots depicting cell size (assessed by FSC-A with flow cytometry) relative to DNA content (assessed by Sytox staining with flow cytometry) for (C) G1 cells (0 minutes after α-factor release) or (D) G2/M cells (60 minutes) for *MLP1-AID mlp2Δ* or *MLP1-AID mlp2Δ mrc1Δ* strains with or without the 2μ plasmid. **(E)** Representative ploidy profiles for strains with the same genotypes as in (D) going through mitosis. Samples were collected every 20 minutes following α-factor release. See Methods for details of the *MLP1-AID* depletion regimen. **(F)** Cell cycle progression (% of G2/M cells) assessed by flow cytometry for the genotypes in (D). (Left) Raw and (right) normalized values for cycling cells are shown. **(G)** Correlation between % of cells in G2/M arrest (defined using flow cytometry, see Methods for gating strategy) and % budded cells (defined by microscopy).

**Supplemental Figure 7. Additional data on gene expression changes driven by plasmid super-proliferation, related to Figure 6.** **(A)** GSEA of genes that exhibit plasmid-dependent up-regulation or down-regulation in *MLP1-AID mlp2Δ mrc1Δ* cells, related to Figure 6D. The top five GO biological process categories are shown for each. **(B)** GSEA analysis of genes with deletion expression profiles that correlate with plasmid-dependent expression differences in *MLP1-AID mlp2Δ mrc1Δ* cells, related to Figure 6E. All significant GO biological process categories are shown. **(C)** Protein levels in *MLP1-AID mlp2Δ mrc1Δ* [cir0] and [cir+] cells measured using data-independent acquisition (DIA) mass spectrometry, averaged across triplicates. Genes with statistically significant changes in expression ($p_{adj} < 0.1$, $|\text{fold-change}| > 1.5$) are colored, with the number of differentially regulated host genes indicated. **(D)** Plasmid-dependent changes in mRNA versus protein levels for *MLP1-AID mlp2Δ mrc1Δ* cells, averaged across triplicates. Dots are colored to indicate significance as assessed by each assay and the assays’ agreement. **(E)** Plasmid-dependent changes in mRNA and protein levels of the *DUN1* regulon[6–8] in WT, *mlp1Δ mlp2Δ*, and *MLP1-AID mlp2Δ mrc1Δ* cells. **(F)** mRNA and **(G)** protein levels for the four different 2μ genes in WT, *mlp1Δ mlp2Δ*, and *MLP1-AID mlp2Δ mrc1Δ* cells, related to Figure 6I.

**Supplemental Figure 8. Additional data supporting increased DNA damage and compromised genomic integrity driven by plasmid super-proliferation, related to Figure 7.** **(A-C)** Representative Western blots depicting three different DNA damage markers throughout the cell cycle (time relative to α-factor release) in *MLP1-AID mlp2Δ* or *MLP1-AID mlp2Δ mrc1Δ* cells with or without the 2μ plasmid: **(A)** Rad53, **(B)** Rfa2-pS122, **(C)** γH2A (Hta1/2-pS129). Pgk1 was used as a loading control. **(D)** Quantification of blots in (A-C). For details on quantification, see Methods. **(E)** Representative images of cells with the same genotypes as in (A) containing the DNA damage marker Rad52-GFP and histone Htb1-mCherry. Scale bar, 5μm. **(F)** Quantification of the number of Rad52 foci observed in cells of each genotype in (E). Statistics compare the percent of cells with severe DNA damage (3+ foci). **(G)** Quantification of the proportion of cells with a Rad52 focus at different cell cycle stages, for the strains imaged in (E). **(H)** Quantification of the proportion of cells with 3+ Rad52 foci at different cell cycle stages, for the strains imaged in (E). **(I)** Quantification of the average number of Rad52 foci in different cell cycle stages, for the strains imaged in (E). **(J)** Quantification of the frequency of nuclear fragmentation and/or non-nuclear DNA observed for WT or *mlp1Δ mlp2Δ* cells with or without the 2μ plasmid. Statistics compare the frequency of cells with any aberrant nuclear morphology.
