## Supplemental Figures for "Dysregulation of a native eukaryotic plasmid reveals host factors required for surviving high ecDNA burden"

### Supplemental Figure 1

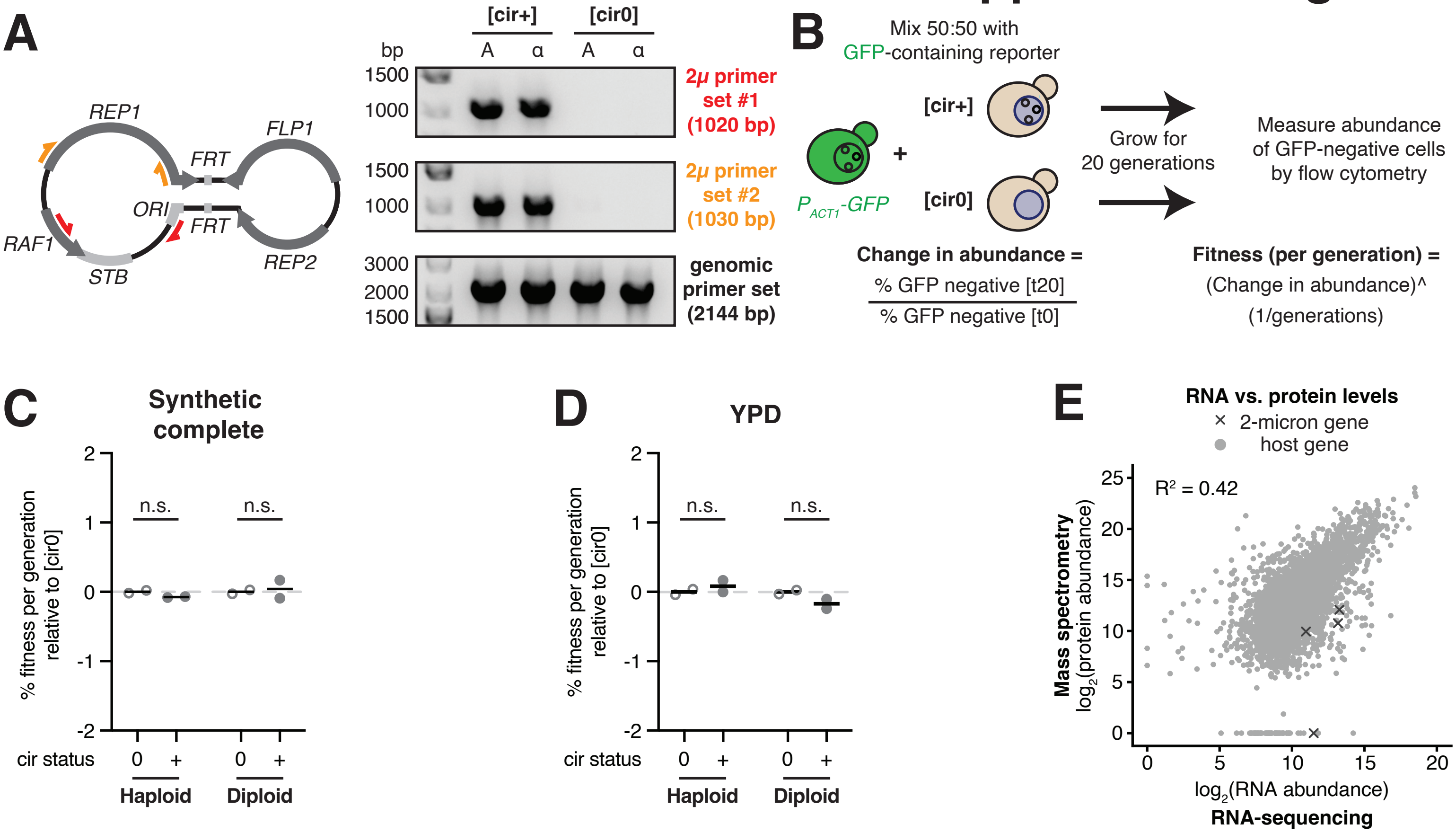

### Supplemental Figure 2

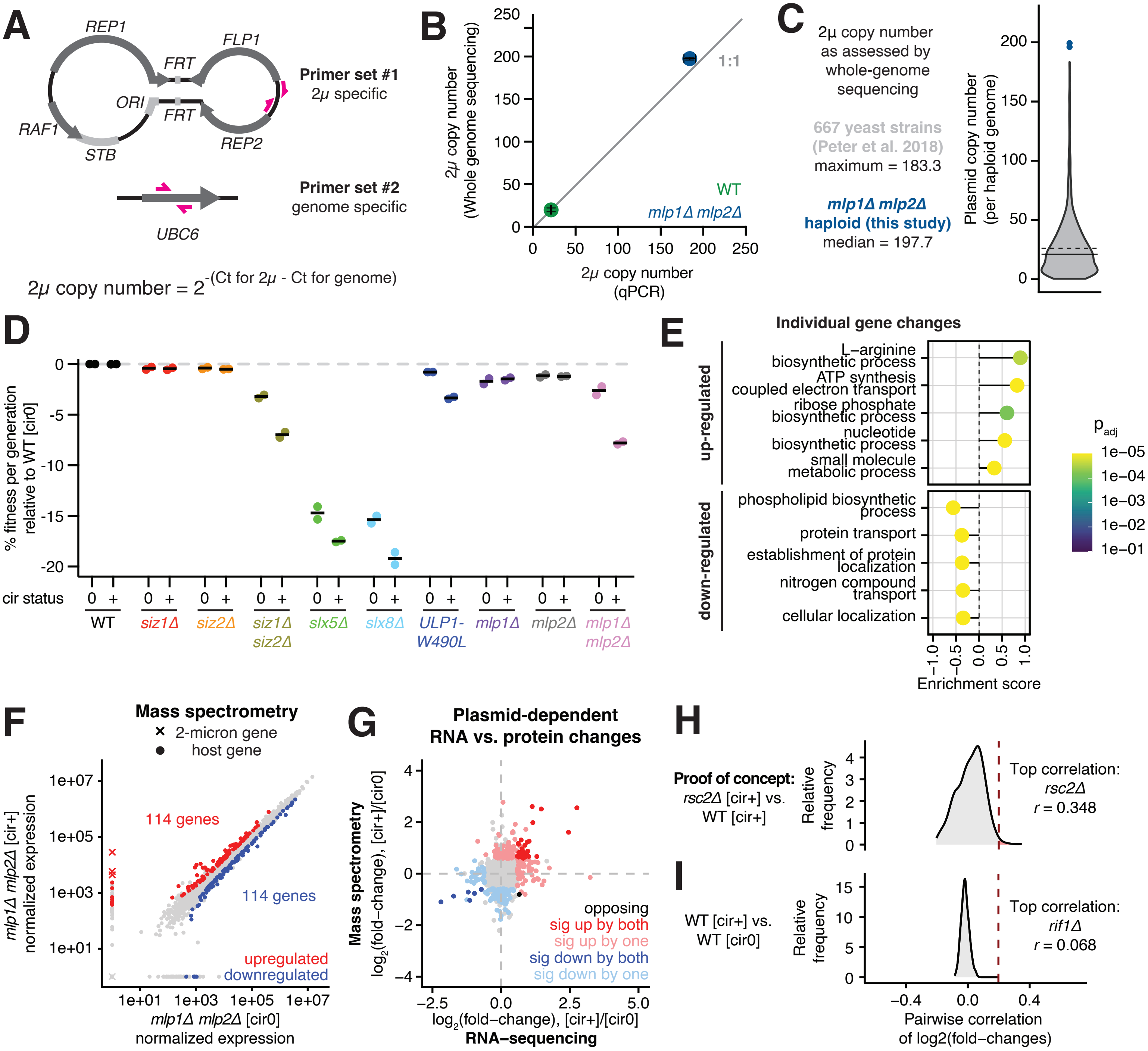

### Supplemental Figure 3

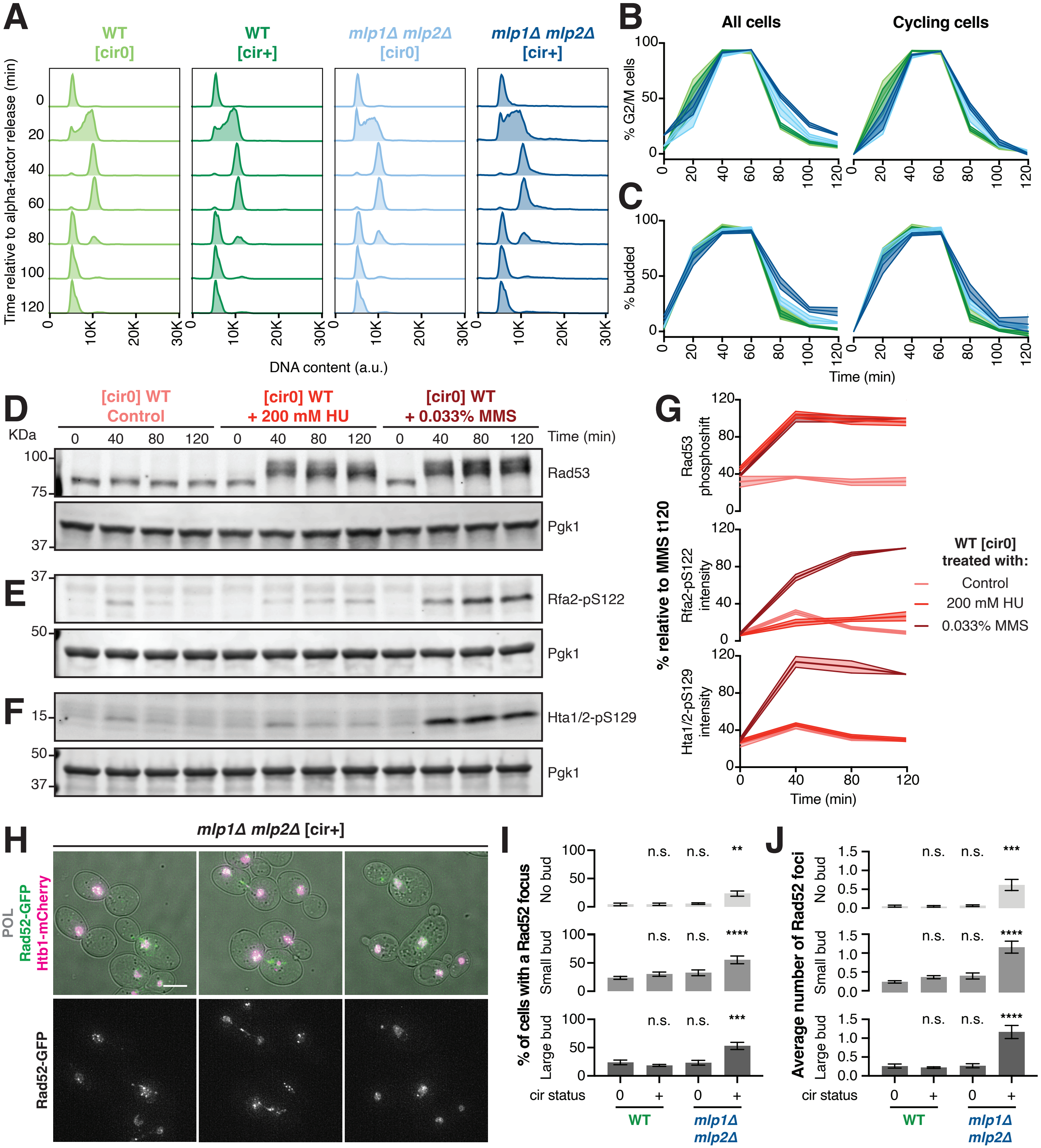

### Supplemental Figure 4

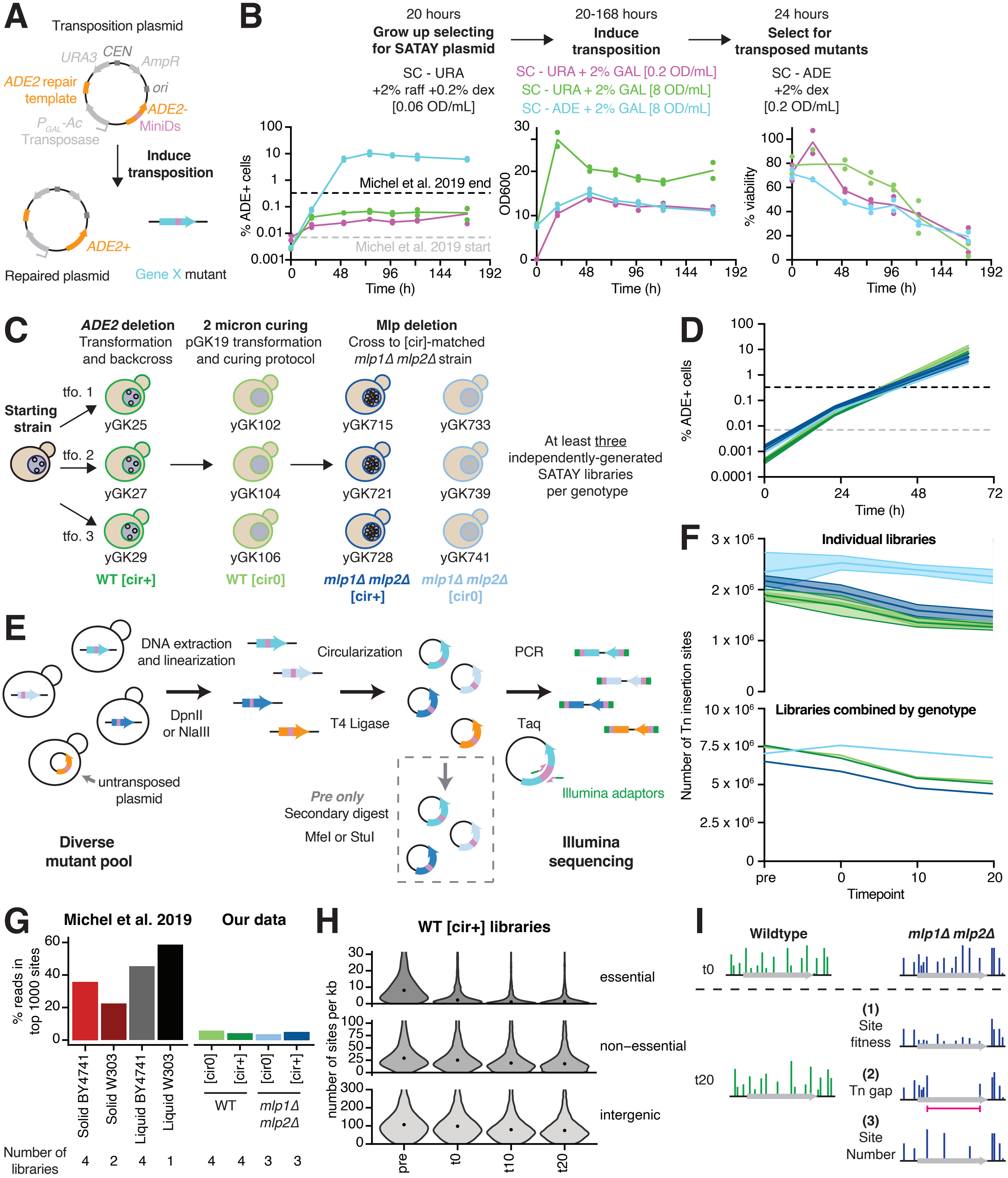

### Supplemental Figure 5

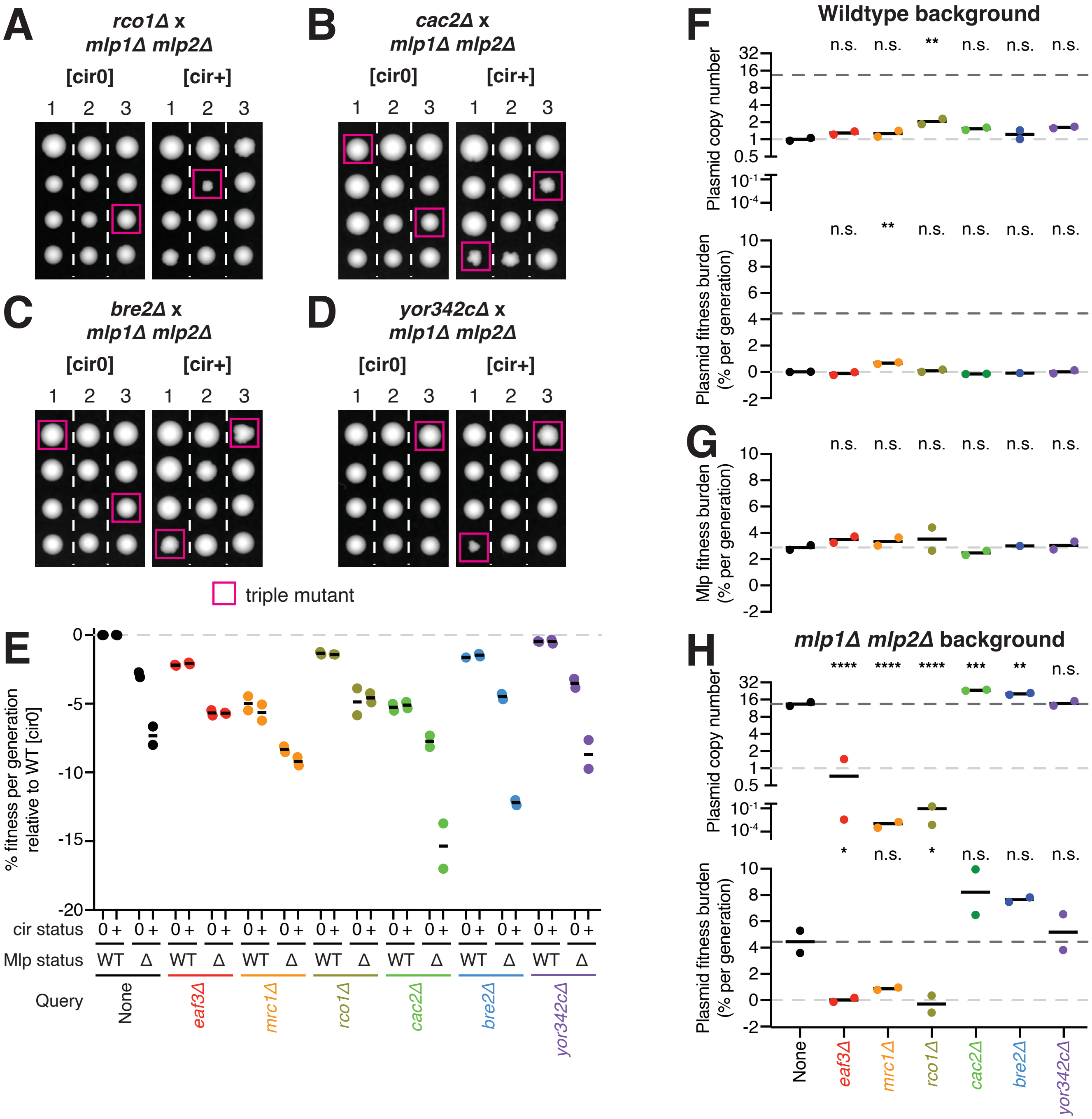

### Supplemental Figure 6

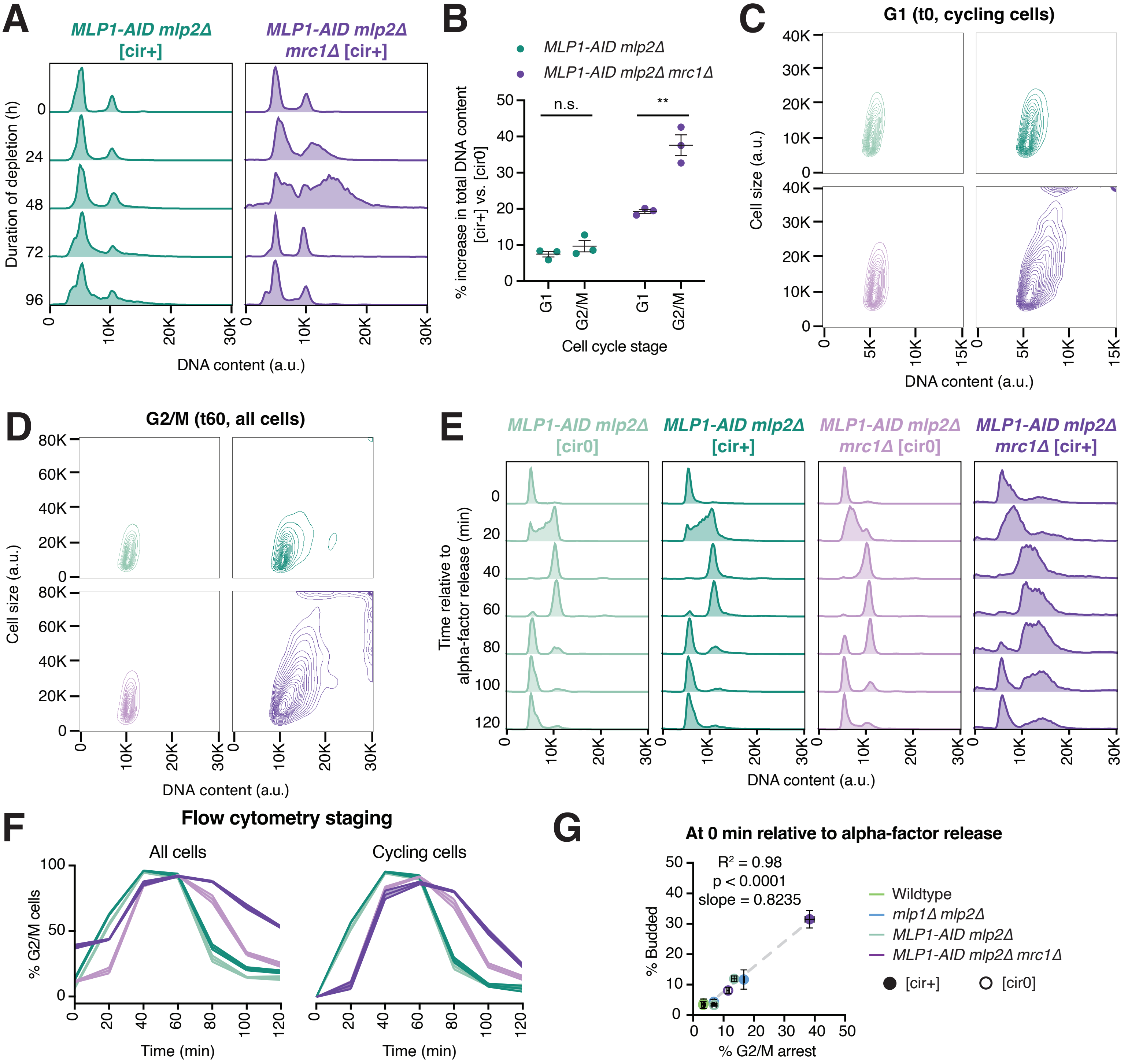

### Supplemental Figure 7

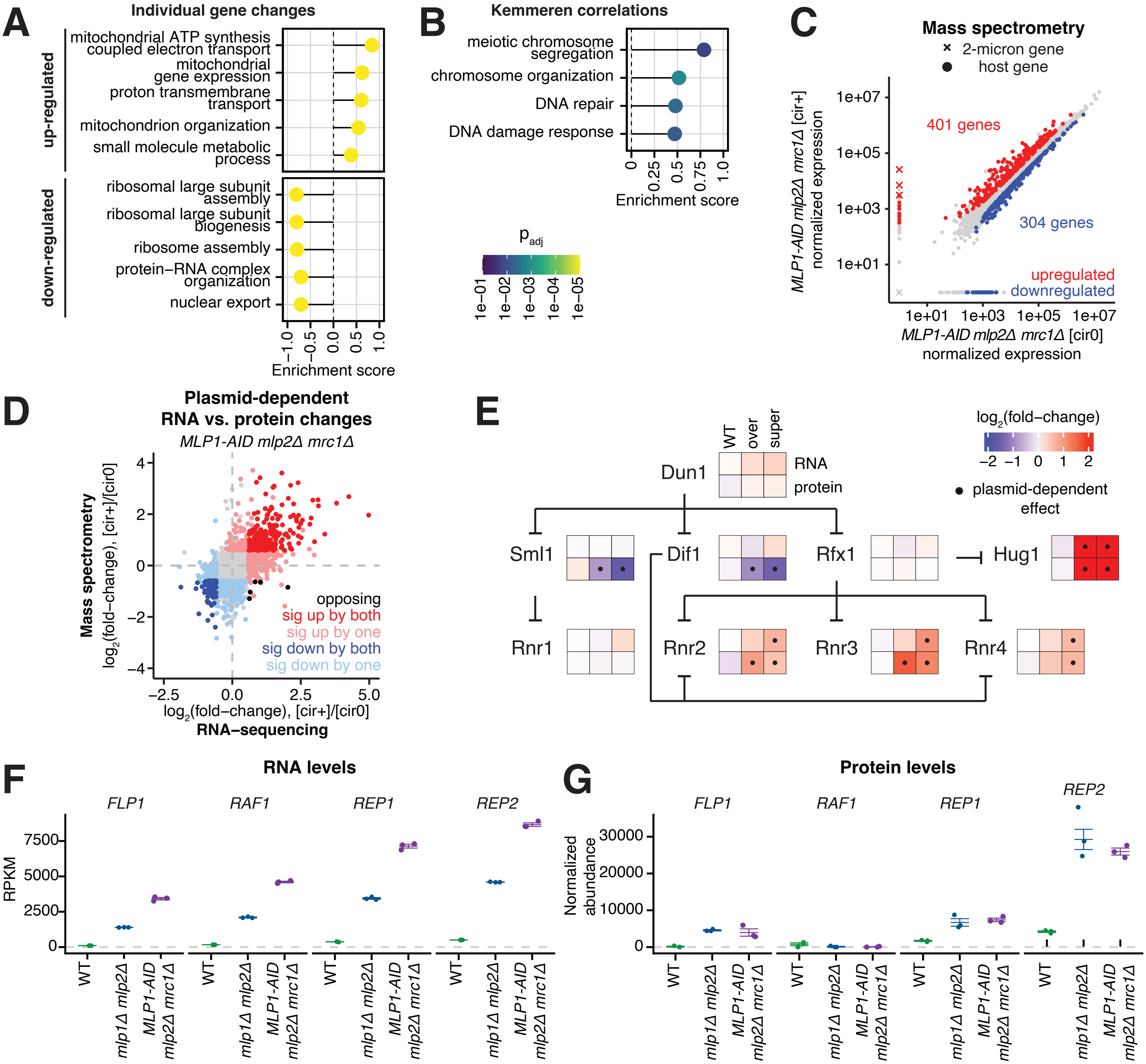

### Supplemental Figure 8

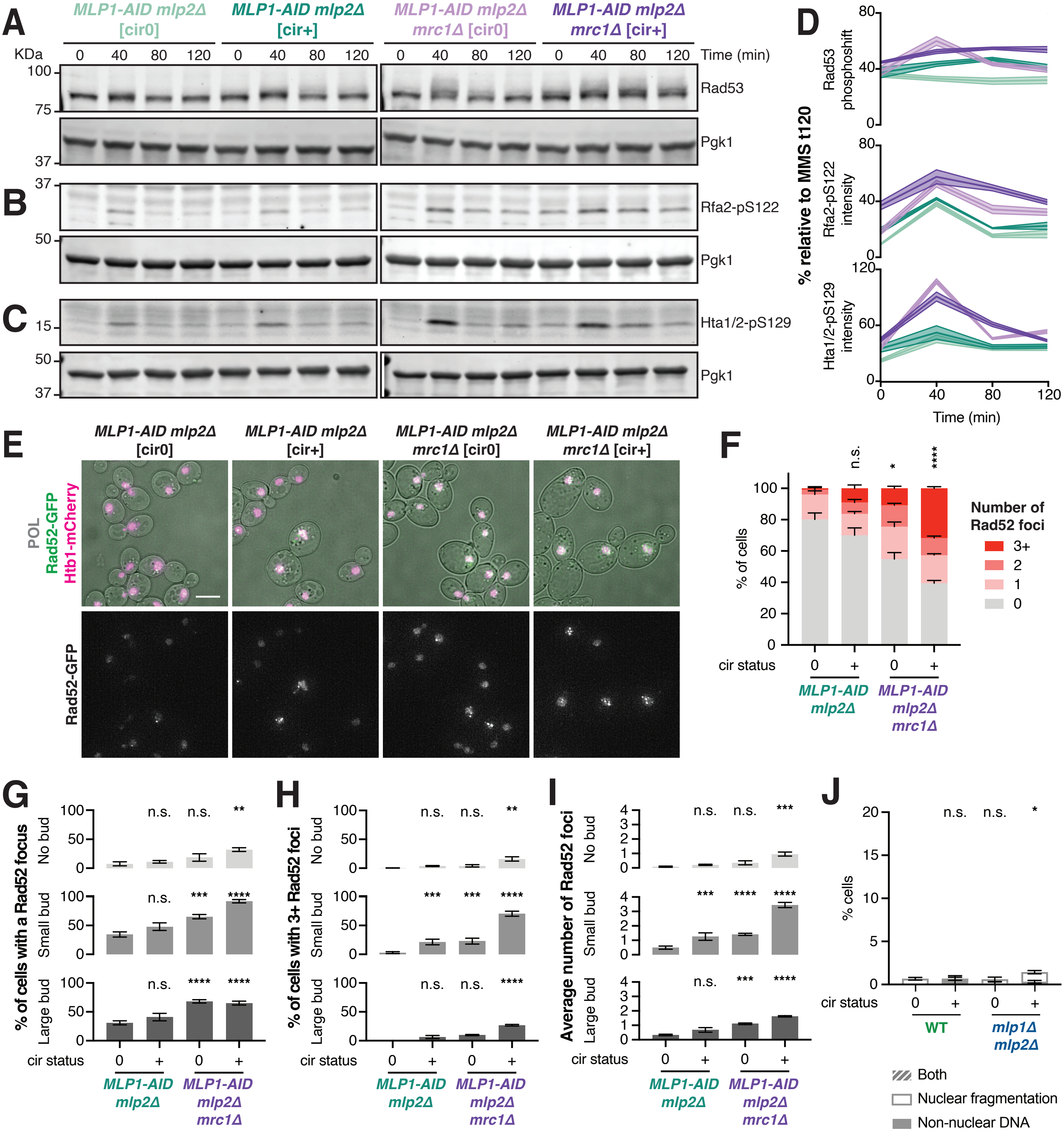
